# A Large Language Model-Driven Nanozyme Database Enables Machine Learning-Guided Discovery of Hydrolase Mimics

**DOI:** 10.64898/2026.11.29.770096

**Authors:** Jiang Du, Yihan Tang, Chenxin Zhu, Bing Jiang, Yunlei Chen, Bin Zhang, Hui Wei

## Abstract

Nanozymes are nanomaterials with enzyme-like catalytic activities that have attracted considerable research interest and accumulated massive literature results. However, given the highly heterogeneous and scattered nature of nanozyme data, the absence of a highly efficient, comprehensive, and sustainable data-extraction strategy to construct the universal large-scale nanozyme database has become a critical bottleneck, seriously limiting the data-driven rational design of nanozymes. Herein, a multi-turn-large language model (LLM) framework (termed Triple LLM) integrating prompt engineering with self-reflection/correction mechanisms is developed to achieve high performance in accuracy (0.906), recall (0.873), and scalability for complex heterogeneous data extraction. Subsequently, large-scale data extraction is performed to construct the nanozyme database, comprising nearly 70000 pieces of data entries from 3939 publications with sustainable update capability. Furthermore, machine learning (ML) models are developed for multi-label classification of seven enzyme-like types and, in particular, for regression of hydrolase-like activity, achieving high performance with an area under the receiver operating characteristic curve (AUC) of 0.95 and a coefficient of determination (R^2^) of 0.64, respectively, which demonstrates the availability and value of the database. SHapley Additive exPlanations (SHAP) analysis reveals the relationships captured by the models between features and enzyme-like activity. Finally, the optimized classification and regression models are applied for global screening of the database, recovering potential false-negative materials in the original data and identifying candidates for highly active hydrolase-like nanozymes. This study offers a generalizable strategy for extracting complex heterogeneous data from the literature to construct large-scale databases across different research domains, and demonstrates the potential of ML for data-driven rational design based on such databases.

## Introduction

Enzymes are highly efficient and specific biological catalysts that play pivotal roles in diverse fields, ranging from biomedicine and fine chemical synthesis to biosensing and food processing. Nanozymes are nanomaterials with enzyme-like catalytic activities, addressing the limited stability and high cost of enzymes by mimicking their functions while retaining characteristics of nanomaterials.^1^ Since the discovery of ferromagnetic nanoparticles with intrinsic horseradish peroxidase activity,^2^ nanozymes have attracted considerable interest owing to advantages such as low cost, high stability, long-term catalytic ability, rich surface chemistry, and tunable functional structure.^3–5^ Nanozymes have demonstrated strong capabilities and considerable promise across various fields, ranging from *in vitro* biosensing and *in vivo* disease theranostics to environmental monitoring and remediation, as well as food safety and agricultural applications.^6–14^ After considerable development, more than 1000 nanozymes have been reported. However, a large number of them were identified serendipitously or through trial-and-error methods, which synthesized various materials with different structures (size, shape, composition, *etc*.) under different conditions, and then conducted iterative tests to find the optimum.^15^ These conventional strategies fail to predict performance before experiments, nor can provide subsequent optimizations, resulting in only moderate nanozyme activity. Therefore, more efficient strategies are needed to develop high-performance nanozymes.

Artificial intelligence (AI) for science demonstrates powerful capabilities beyond traditional methods and is promoting data-driven strategy as a new rational design research paradigm. This paradigm relies on high-quality data, wherein large databases such as the Protein Data Bank (PDB) play a pivotal role.^16^ Although nanozyme research has generated a substantial volume of multidimensional experimental data, most existing data-driven studies rely on relatively small, manually assembled datasets rather than comprehensive databases. This is largely because nanozyme data and their formats in publications are scattered and heterogeneous. Moreover, manual data collection is labor-intensive and costly, yields limited data items and small data volumes, and suffers from poor data quality and sustainability. Thus, efficient and comprehensive strategies are urgently needed for literature analysis, data extraction, and large-scale database construction. Large language models (LLMs) are capable of understanding and generating natural language text, and demonstrate formidable capabilities in complex scientific tasks, such as data extraction, chemical prediction, and condition optimization, along with ultimate acceleration of material discovery and synthesis development.^17–23^ Prompt engineering, together with diversified collaboration and interaction among LLMs, further promotes more comprehensive and accurate outputs.^24–27^ Machine learning (ML) is a powerful and accessible AI method that focuses on using data and algorithms to simulate human learning, enabling efficient classification and prediction of unknown data after rigorous training.^28, 29^ Given the complexity and diversity of the nanozyme chemical space, ML based on the constructed database can efficiently reveal the underlying relationships between nanozyme features of external conditions and intrinsic properties and enzyme-like activities, promoting the rational design of specific nanozymes.^28–30^

Herein, we integrated literature analysis, data-item identification, parameter extraction, and structured output by employing LLMs, and built a universal large-scale nanozyme database covering five major categories (Kinetics, Material, Synthesis, Application, and Reference) with a total of 50 core data items. The prompts were optimized through prompt engineering (such as chain-of-thought), and self-reflection and correction mechanisms were developed to construct the multi-turn-LLM framework (termed Triple LLM), which significantly improved the accuracy, completeness, and scalability of complex heterogeneous data extraction, with accuracy and recall ratios of 0.906 and 0.873, respectively. Subsequently, we extracted nearly 70000 pieces of data entries from 3939 publications to establish the nanozyme database. Following data cleaning and integrating of the database, feature engineering, model training, and hyperparameter optimization were employed to develop a multi-label classification ML model for seven enzyme-like types and, in particular, a regression ML model for hydrolase-like activity. To provide insight into the black-box behavior of ML models, SHAP (SHapley Additive exPlanations) analysis was introduced to elucidate the model-level contribution of features to predictions. Finally, the optimized classification and regression ML models were applied to the global screening of the database, identifying candidates for highly active hydrolase-like nanozymes while previously unannotated in the original data.

## Results and Discussion

### Overall Workflow

The overall workflow of large-scale database construction and its typical application in activity prediction was illustrated in Figure 1. Although interactive dialogue interfaces serve as the paradigm for LLMs in question-answering tasks^31^, they fail to automatically extract large-scale literature data, requiring intensive human intervention for inefficient processes. Therefore, we developed an automated pipeline of encapsulated Python scripts based on LLMs. Prompt engineering, as well as self-reflection and self-correction mechanisms, were leveraged for multi-turn-LLM framework to improve literature extraction performance and scalability. Consequently, massive amounts of structured literature data were extracted, and the publicly accessible universal nanozyme database was established (http://nanozymes.net, see the Overview of the Nanozyme Database for more information).^32, 33^

**Figure 1.**
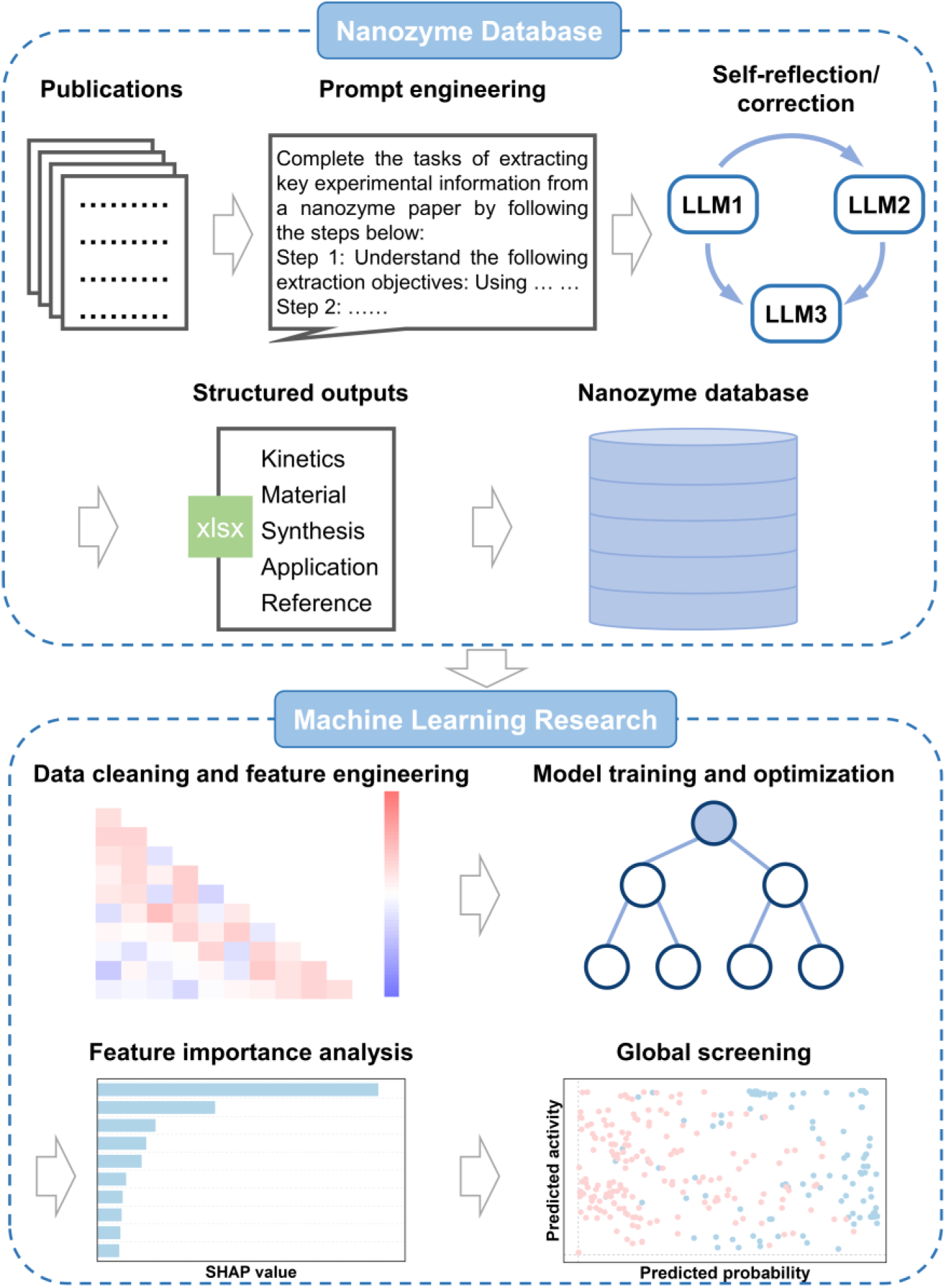
Global workflow of large-scale nanozyme database construction and its ML application. The upper panel depicts the multi-turn-LLM-driven extraction process for nanozyme database construction, where publications are processed via specially designed prompt engineering and self-reflection/correction mechanisms to generate structured outputs across five categories (Kinetics, Material, Synthesis, Application, and Reference). The lower panel illustrates the ML pipelines for classification and regression, encompassing data cleaning and feature engineering, model training and optimization, as well as SHAP-based feature importance analysis, which ultimately guide the global screening to identify high-affinity hydrolase mimics.

Enzyme-like types and kinetic parameters in the database were used as the prediction targets for classification and regression ML models, respectively. Other extracted data items were defined as input descriptors. Subsequently, data cleaning and feature engineering, along with model training and optimization, were employed to identify and train optimal ML models, covering classification and regression. SHAP-based feature importance analysis was then performed to quantify the contribution of each feature to model predictions and describe the associative patterns the models have learned. Finally, global screening of the full database was performed using the optimized models, in which the hydrolase-like probabilities and corresponding activities were predicted by classification and regression models, respectively.

### Nanozyme Database Construction Based on the Automated Multi-Turn-LLM Framework

Nanozyme publications typically report enzyme-like catalytic properties, physicochemical characterizations, synthesis procedures, and corresponding applications. Following in-depth discussions with nanozyme experts, we systematically identified and determined the core parameters to be recorded in nanozyme database, covering five major categories with a total of 50 core data items. The major categories are Kinetics, Material, Synthesis, Application, and Reference. Kinetics describes catalytic behavior, including kinetic parameters such as *V*_max_, *K*_m_, and *k*_cat_, as well as enzyme-like types, substrates, and the corresponding activity-testing conditions. Material covers physicochemical properties such as size, morphology, and surface modification. Synthesis details the preparation process, including methods, reagents, and reaction conditions. Application covers application fields, targets, multifunctionality, and related performance. Reference includes article title and DOI. As shown in Table S1, this core item system serves as a standardized framework for literature extraction, database organization, and subsequent ML modeling.

To ensure the quality of structured data in the nanozyme database, we systematically evaluated the performance of several LLMs, using processing time, cost, output tokens, output efficiency, accuracy ratio, recall ratio, and F1 score. Before this evaluation, prompt engineering was employed to improve the overall completeness and accuracy of LLM outputs. As shown in Figure 2a, except for Gemini 3 Pro Preview, all models had acceptable processing time, approximately 60 seconds or less per publication, covering the main text and supporting information (SI). Similarly, except for Claude Opus 4.5, all models had acceptable costs, approximately CNY 2 or less per publication, covering the main text and SI, with DeepSeek-V3 having a unique price advantage (Figure 2b). GPT models showed high output efficiency (Figure S1), but GPT-5.1 generated substantially more output tokens than the other models, resulting in redundant content with reduced accuracy ratio, whereas DeepSeek-V3 generated very little content that lowered recall ratio (Figures 2c-e). Comprehensively considering F1 score, time, and cost, Gemini 2.5 Pro with the highest F1 score of 0.811 (Figure 2f), acceptable processing time, and low cost, was selected as the superior model for further development, with corresponding accuracy and recall ratios of 0.830 and 0.809, respectively.

**Figure 2.**
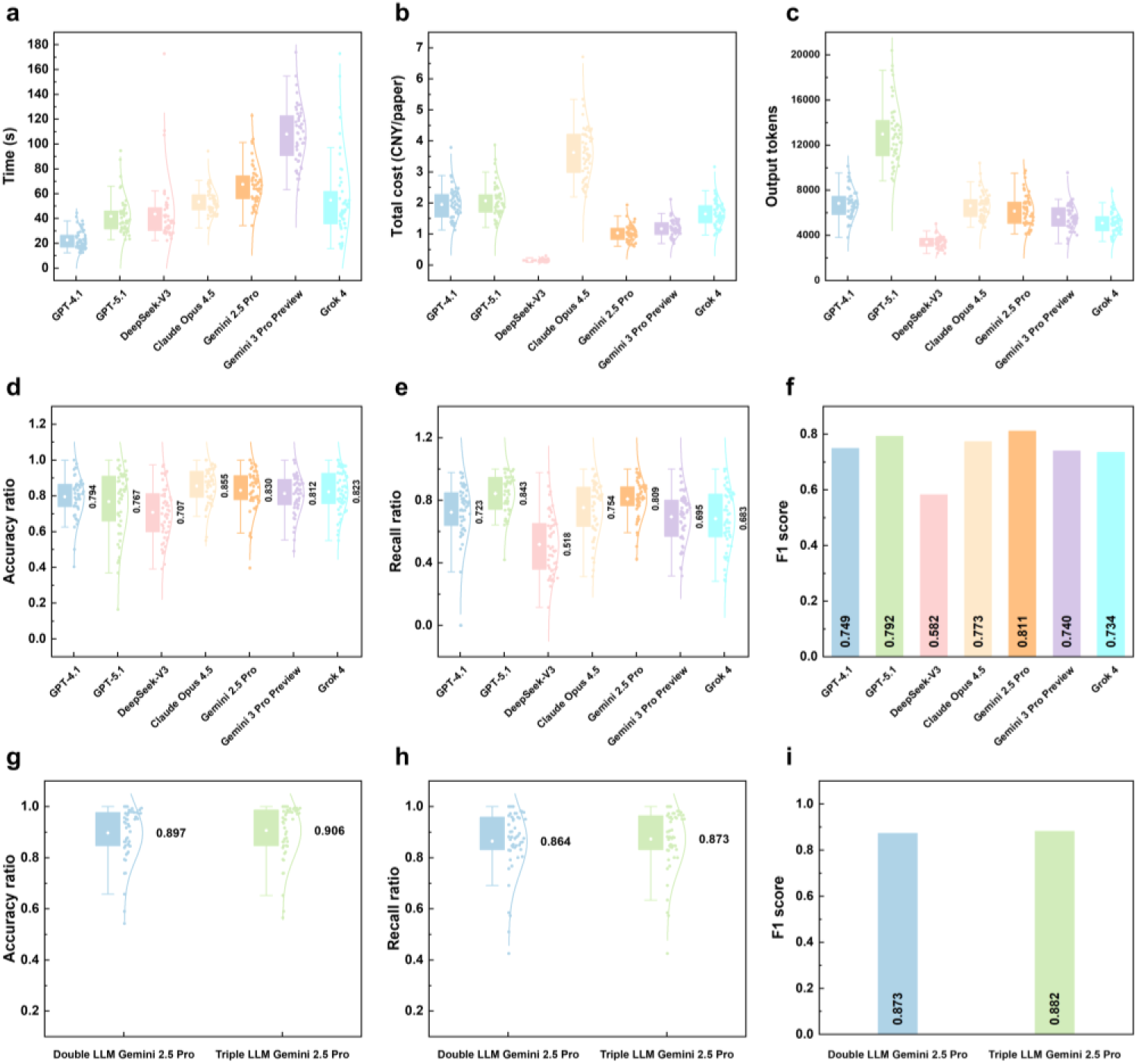
Key performance metrics of single- and multi-turn LLM framework for literature data extraction. (a-e) Box plots per publication for processing time (a), monetary cost (b), output tokens (c), accuracy ratio (d), and recall ratio (e) across different single LLMs. (f) Overall F1 score across different single LLMs. (g-h) Box plots per publication for accuracy ratio (g) and recall ratio (h) across multi-turn LLM. (i) Comprehensive F1 score across multi-turn LLM.

Nevertheless, the performance of Gemini 2.5 Pro alone was insufficient for the intended large-scale database construction. To further improve extraction performance while maintaining manageable time and cost, we incorporated iterative self-reflection and self-correction into the task-specific prompt engineering workflow, enabling the model to analyze and summarize its own errors and correct them, thereby improving the accuracy, completeness, and scalability for extracting complex heterogeneous data. As shown in Figures 2g-i, after the first reflection and correction, the Double LLM configuration increased accuracy ratio from 0.830 to 0.897, recall ratio from 0.809 to 0.864, and F1 score from 0.811 to 0.873. After the second reflection and correction, the Triple LLM configuration mainly resolved the conflicting results and enforced strict output formatting for the final datasets, enabling further improvements in accuracy ratio to 0.906 and recall ratio to 0.873, and achieving the highest overall performance of 0.882. Although the incremental gain of Triple LLM over Double LLM was modest, its output refinement and structural adjustment were pivotal for standardization of structured database, and no additional turns were needed. The mixed-LLM configuration was also evaluated, observing that the accuracy ratio and F1 score of mixed Double LLM configuration decreased significantly to 0.773 and 0.780, respectively. This was due to the inheritance of the redundant output characteristic from GPT-5.1. In addition, the performance of mixed Triple LLM configuration continued to decline because of the increased difficulty of making final judgments (Figure S3). Therefore, the original Triple LLM configuration was selected for large-scale literature extraction.

We have performed data extraction to the main texts and SI of 3939 publications, with provisions for incorporating additional publications in future database updates. Notably, owing to the significant heterogeneity in nanozyme research, that is, the data measured for the same compositional material may vary under different synthesis and testing conditions, we treated them as distinct materials and assigned them separate identifiers. Furthermore, nanozymes often exhibit multiple enzyme-like activities. Consequently, the database has currently contained 13464 material records, with approximately 70000 pieces of data in total.

### Visualization and Analysis of the Nanozyme Database

Data distributions within the nanozyme database were visualized and analyzed, presenting the current research landscape and development trends in nanozymes (Figure 3). It is worth noting that the classification of enzyme-like types we have adopted here is primarily based on prevailing conventions in nanozyme publications, rather than the Enzyme Commission (EC) classification system. For example, catalase (CAT) and glutathione peroxidase (GPx) are grouped functionally into the broad peroxidase (POD) category, which corresponds to the EC 1.11.1 sub-subclass, using peroxides (such as H_2_O_2_) as electron acceptors to catalyze oxidation reactions, although the term POD in a narrow sense often refers specifically to classical peroxidase such as horseradish peroxidase (HRP). Likewise, glucose oxidase (GOx) is a specific member of the oxidase (OXD) group, using O_2_ as an electron acceptor. In this study, these enzyme categories: CAT, GPx, POD, GOx, and OXD, as well as superoxide dismutase (SOD) and hydrolase, were treated as independent targets to reflect the specific experimental assays reported in publications.

**Figure 3.**
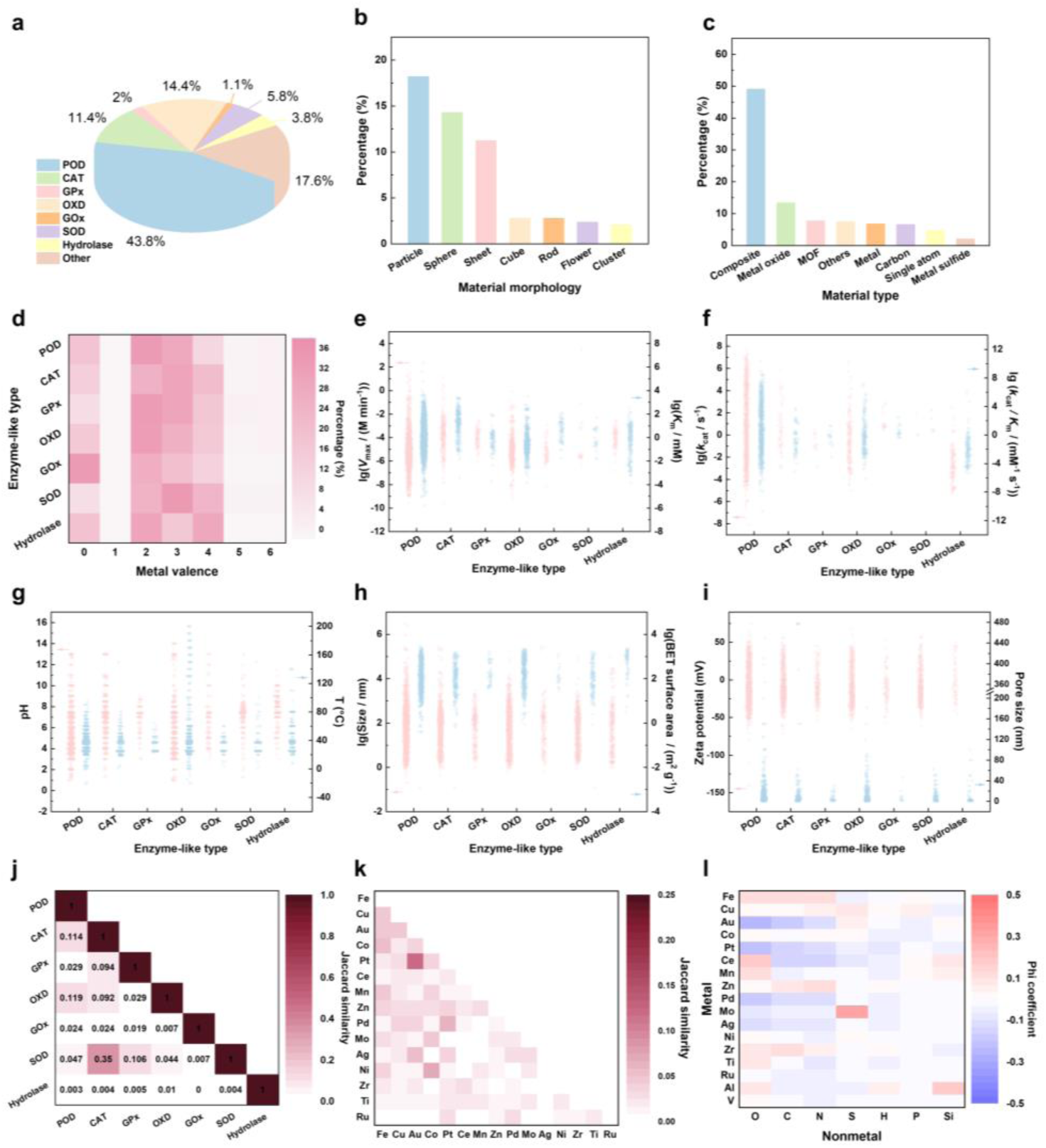
Data presentation and analysis of the nanozyme database. (a-c) Distributions of enzyme-like type (a), material morphology (b), and material type (c). “Other” indicated less frequent catalytic types in nanozymes, such as laccase and haloperoxidase, as well as free radical scavenging activity. (d) Heatmap of enzyme-like types versus metal valences. (e-f) Distributions of log-transformed kinetic parameters: *V*_max_ (red) and *K*_m_ (blue) (e); *k*_cat_ (red) and *k*_cat_/*K*_m_ (blue) (f). (g) Distributions of experimental conditions for pH (red) and temperature (T, blue). (h-i) Distributions of material characterizations: log-transformed size (red) and Brunauer–Emmett–Teller (BET) surface area (blue) (h); zeta potential (red) and pore size (blue) (i). (j-l) Statistical co-occurrence analysis: Jaccard similarity matrix among different enzyme-like types (j); Jaccard similarity matrix among common metal elements (k); Phi coefficient heatmap between common metals and nonmetals (l).

As shown in Figure 3a, studies of redox-related nanozymes predominated, consistent with substantial interest in reactive oxygen species (ROS) regulation. Hydrolase-like nanozymes were much less frequently represented, potentially reflecting the challenges of complex substrate-specific recognition and hydrolysis using inorganic nanomaterials.^34^ This imbalance highlighted an opportunity to investigate hydrolase-like nanomaterials. As shown in Figure 3b, generic terms such as “particle” were frequently encountered because LLMs directly extracted information from publication text. “Particle” (18.19%) and “sphere” (14.28%) dominated the morphology distribution, attributed to their advantages such as mature synthesis and easy modification. In addition, “sheet” (11.23%) also accounted for a large percentage and ranked third, reflecting the rise of two-dimensional material research for nanozymes, which offers larger specific surface areas and more active sites. In particular, the diverse morphologies demonstrated the great potential of nanozyme morphology engineering. The material type was dominated by composites (49.02%), primarily because the design of nanozymes has shifted from early single-component to interfacial effects and coordinated regulation of composites, meeting the requirements of higher performance and specific applications (Figure 3c). Figure S4 presented the elemental compositions of nanozymes within the database. Fe was the most prevalent metal element, corresponding to Fenton-like reactions in the POD-like catalytic process; O, C, and N were predominant nonmetal elements for coordination and support. The oxidation states of metals in nanozymes were mainly concentrated at 0 and +2 to +4, though different enzyme-like types exhibited distinct preferences (Figure 3d).

The kinetic parameters spanned several orders of magnitude (Figures 3e-f). Specifically, the catalytic activities of nanozymes were governed by both intrinsic factors (such as composition and oxidation state) and external conditions (such as temperature and pH), leading to inconsistent activity values of the same material across different testing conditions or experimental procedures. Additionally, kinetic parameters for SOD were particularly rare, primarily because SOD-like nanozymes were mainly applied for antioxidant applications, and researchers mostly focused on their scavenging ratio toward O_2_^·-^ rather than kinetics. The activity testing conditions were highly diverse, suggesting that, compared with enzymes, nanozymes can operate under extremely acidic, alkaline, and high/low-temperature conditions (Figure 3g). Figures 3h-i reflected the huge span from sub-nanometer clusters to mesoporous materials of nanozymes, demonstrating the diversity and comprehensiveness of our database.

Jaccard similarity and Phi coefficient matrices of enzyme-like types clearly showed that CAT had the highest co-occurrence tendency with SOD, followed by GPx (0.106), which corroborated the antioxidant defense network in biology: SOD converts O_2_^·-^ to H_2_O_2_, and CAT and GPx subsequently decompose it into water (Figures 3j and S5). Conversely, the co-occurrence tendencies of POD and hydrolase with other enzyme-like types were generally low, indicating that they were often studied independently. The Jaccard similarity of metals indicated relatively high co-occurrence tendencies for combinations such as Fe-Mn, Fe-Co, Ni-Co, Pt-Pd, Pt-Au, and Au-Ag, reflecting the mainstream strategy of multi-metal synergy or alloying to enhance the activity of nanozymes (Figure 3k). The Jaccard similarity of metal-nonmetal pairs revealed significant co-occurrence overlaps for Mo-S, Fe-O, Fe-N, and Au-S combinations (Figure S7), and the phi coefficient further indicated the intrinsic affinities of Mo-S (MoS_2_ characteristic), Au-S (thiol coordination), Fe-N (single-atom characteristic), and Fe-O (iron-based oxide characteristic) (Figure 3l).

### Explainable Classification Machine Learning Based on the Nanozyme

### Database

To demonstrate the availability and value of our nanozyme database, we subsequently performed ML studies using the data from our database. Since the catalytic activity of nanozymes is primarily determined by both intrinsic factors and external conditions, and to avoid overcomplicating the ML models, we mainly focused on Kinetics and Material datasets for ML analysis.

Kinetics and Material data from the nanozyme database were extracted and merged via a left join using the (Ref, MID) unique identifier, where Ref and MID denoted the identifiers of each publication and nanozyme, respectively. Based on the enzyme-like types extracted from publications, seven multi-label classification targets were constructed: POD, CAT, GPx, OXD, GOx, SOD, and hydrolase. To eliminate data leakage caused by highly similar data within the same publication, we adopted a group random partitioning strategy based on Ref and divided the dataset into a training set (80%) and a test set (20%). This strategy not only ensured that data from the same publication were confined exclusively to one set, but also maintained highly consistent label proportions across both sets, displaying a typical long-tail distribution and thereby enabling rigorous and reliable evaluation of generalization ability for ML models (Figure 4a).

**Figure 4.**
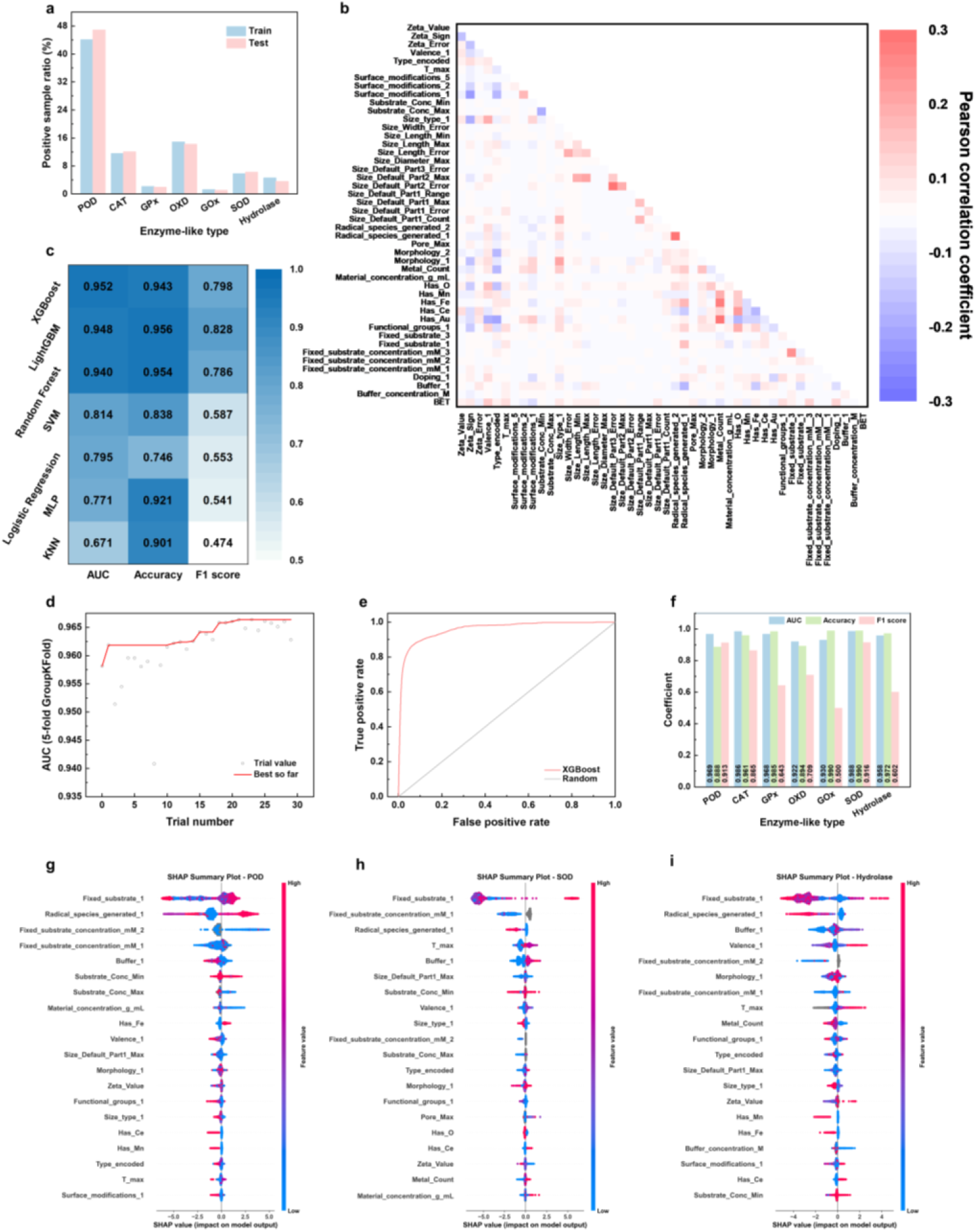
Explainable multi-label classification ML of the nanozyme database. (a) Sample distribution of seven enzyme-like labels. (b) Pearson correlation coefficient heatmap of the screened features. (c) Performance comparison heatmap of seven ML models. (d) Optuna Bayesian optimization curve of the final XGBoost model. (e) ROC curve of the final XGBoost model on the test set. (f) Detailed performance of the final XGBoost model across seven enzyme-like labels. (g-i) SHAP summary plots for representative labels: POD (g), SOD (h), and hydrolase (i).

Following data cleaning and systematic feature engineering, non-numeric features in the original data were transformed via integer mapping and one-hot encoding, yielding a high-dimensional numerical feature matrix. To eliminate redundant information and reduce the risk of overfitting, we adopted a three-stage feature-screening funnel comprising variance screening (Figure S8), mutual information screening (Figure S9), and correlation elimination (Figure 4b), yielding a refined feature set free of multicollinearity for classification modeling. Seven ML classification models were introduced for training and prediction: XGBoost (eXtreme Gradient Boosting), LightGBM (Light Gradient Boosting Machine), Random Forest, SVM (Support Vector Machine), Logistic Regression, KNN (K-Nearest Neighbors), and MLP (Multilayer Perceptron).^35–40^ To efficiently evaluate the performance of seven models for classification, 30% of the training set data (sample fraction = 0.3) was used for preliminary model comparison and hyperparameter search (Figures 4c and S10). As observed, the ensemble tree models, XGBoost, LightGBM, and Random Forest, significantly outperformed traditional ML models owing to their strong capability in capturing complex nonlinear feature interactions, with macro-average areas under the receiver operating characteristic curve (AUCs) all exceeding 0.94, and the AUCs on POD, CAT, and SOD labels reaching 0.95 (Figure S11). In contrast, Logistic Regression, MLP, and KNN performed poorly, which was attributed to the highly nonlinear feature space of nanozymes.

Given the similar performance among tree models, XGBoost with a slightly better AUC was selected as the optimal model. The final classification model was trained on the full training set, and 30 fine-tuning trials were conducted using 5-fold GroupKFold cross-validation combined with Optuna Bayesian optimization (using the Tree-structured Parzen Estimator (TPE) sampler). The Optuna optimization curve demonstrated a typical exploration-exploitation process, the best-so-far curve improved stepwise and finally converged and stabilized at approximately 0.96 after 20 trials, though some individual trials fluctuated (dropping to around 0.94) (Figure 4d). This indicated a reasonable hyperparameter search space and high efficiency of the TPE sampler. Hyperparameter importance analysis revealed that model complexity (max_depth) was the dominant determinant of performance, whereas regularization and sampling strategies played a secondary role under the current data configuration (Figure S12). Figure 4e presented the receiver operating characteristic (ROC) curve of the final model on the test set, exhibiting a smooth trajectory and no signs of overfitting. Figure 4f further quantified the AUC, accuracy, and F1 score for each label. The F1 scores of a few classes such as GPx and GOx were relatively low, which was attributable to the extreme sample imbalance. Specifically, their small sample sizes led to a decrease in recall ratio of positive samples, which in turn resulted in a reduction in F1 score. To ensure no data leakage, we conducted rigorous benchmark tests: the labels of the training set were randomly shuffled and the model was retrained. Afterward, the average AUC dropped to approximately 0.5 (the random level), confirming that the model truly learned the biological mapping between features and enzyme-like types.

To identify feature contributions to predictions of specific enzyme-like activities, the SHAP interpretability framework was introduced (Figures 4g-i and S13-14). A consistent model decision-making logic was observed: external factors, especially the substrate and mechanism-related feature (radical species), along with specific test conditions (such as concentrations and buffer), were the most decisive for the final classification model in determining the enzyme-like type. Furthermore, intrinsic factors, especially valence, morphology, functional group, and metal element, also played important roles. Specific metal elements like Fe emerged as notable contributors for POD and OXD, reflecting the prevalence of Fe-based Fenton-like catalytic mechanisms (Figures 4g and S13c). Interestingly, for rare classes like GOx, the model exhibited a feature compensation mechanism: the importance of radical specie dropped significantly, while intrinsic features, such as Au and surface modification, rose in importance. For hydrolase, intrinsic material characteristics were also relatively important (Figure 4i). Metal valence rose substantially in importance, as the catalytic mechanisms of hydrolase-like nanozymes typically rely on the Lewis acidity of metal active sites to polarize water molecules or substrates. Additionally, surface features such as morphology and functional group of materials also played a more important role in predicting hydrolase compared to oxidoreductases, indicating that the prediction of hydrolase-like activity is also highly dependent on the material surface microenvironment.

### Explainable Regression Machine Learning of Hydrolase-Like Activity Based on the Nanozyme Database

The multi-label classification model addressed the qualitative problem of whether a given nanomaterial possesses a certain enzyme-like activity. To further meet the quantitative evaluation requirements for catalytic efficiency in practical applications and further highlight the availability and value of our nanozyme database, we conducted regression ML research on hydrolase, a class rarely studied in nanozyme field.

To determine the regression target, we first evaluated the coefficient of determination (R^2^) of five kinetic parameters and their corresponding log-transformed values (Table S2). Only the logarithmic form of the Michaelis constant (lg*K*_m_) exhibited a fair R^2^ and was therefore taken as the regression target, where *K*_m_ represents the affinity between nanozyme and substrate, with a lower *K*_m_ representing a higher affinity. As shown in the normal quantile-quantile (Q-Q) plot, lg*K*_m_ values closely conformed to the theoretical normal distribution line, indicating that the logarithmic transformation eliminated the skewness of the original data, satisfied the ML model’s assumption regarding the distribution of target variable, and also enabled the predicted values to be evaluated on a consistent scale (Figure 5a). In contrast, the raw *K*_m_ values deviated significantly from the theoretical normal distribution line (Figure S15).

**Figure 5.**
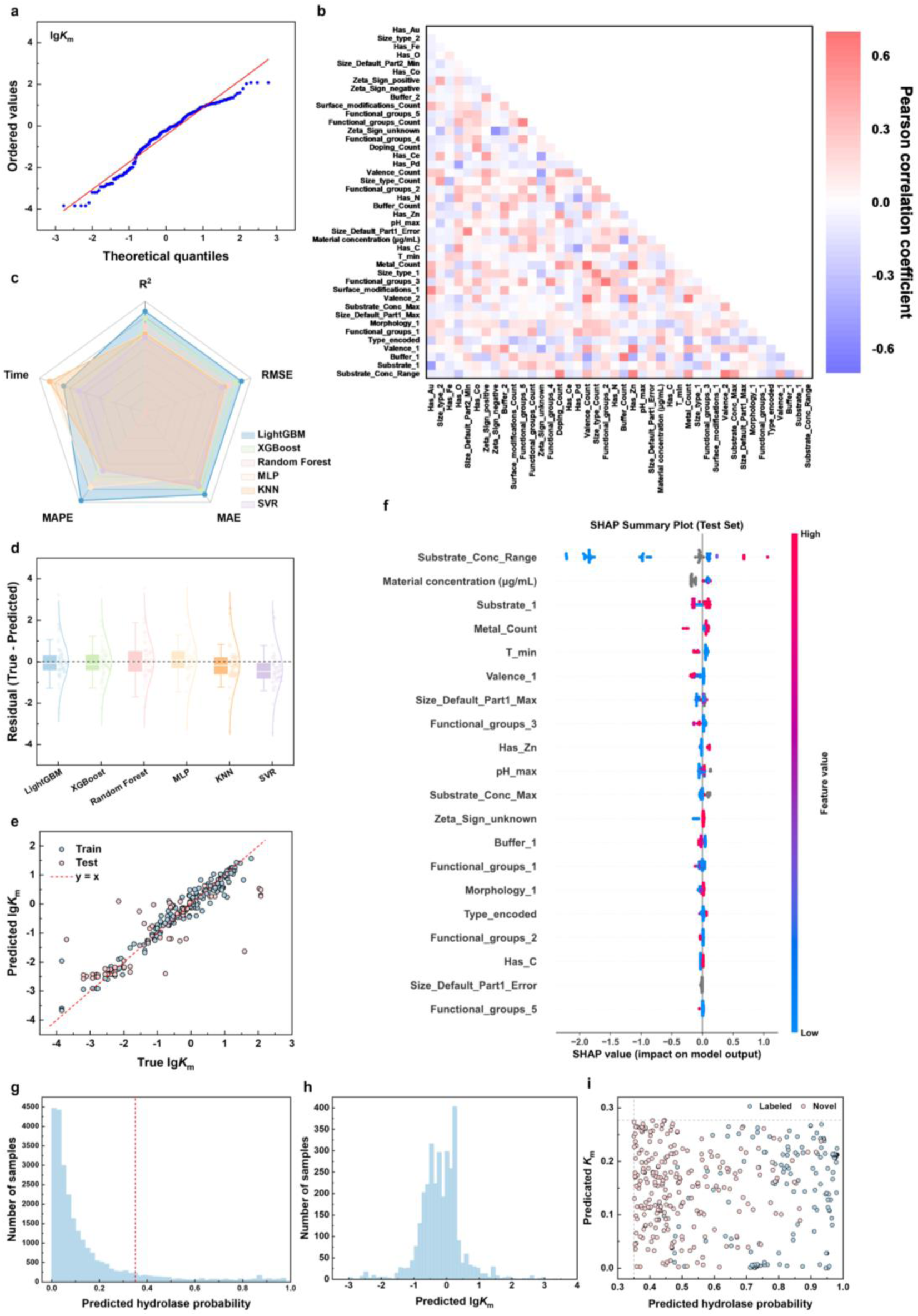
Explainable regression ML of hydrolase-like activity on nanozyme database and high-throughput global screening. (a) Q-Q plot of lg*K*_m_ values. The blue dots represent the ordered observed values of lg*K*_m_, and the red solid line represents the theoretical normal distribution. (b) Pearson correlation coefficient heatmap of the screened regression features. (c) Comprehensive performance radar chart of six regression models evaluated by R^2^, RMSE (root-mean-square error), MAE (mean absolute error), MAPE (mean absolute percentage error), and running time. Smaller errors and shorter time were represented by larger radar areas. (d) Residual box plot of each regression model on the test set. (e) Performance of the optimal regression model (LightGBM) on both training and test sets. (f) SHAP summary plot of the optimal regression model (LightGBM) on the test set. (g) Distribution histogram of predicted hydrolase probabilities for all samples in the entire database, with the red dashed line indicating the optimal classification threshold. (h) Distribution histogram of predicted lg*K*_m_ for hydrolase-like nanozyme candidates. (i) Scatter plot of predicted hydrolase probability versus predicted *K*_m_ for hydrolase candidates, with categorization into labeled and novel materials. The vertical and horizontal dashed lines represented the probability threshold and high-affinity threshold (Q25) for screening, respectively.

We adopted a three-stage strategy analogous to the classification research to obtain the final feature matrix for regression. The Pearson correlation coefficient heatmap in Figure 5b indicated that the overall correlations among the screened features were relatively weak, effectively eliminating multicollinearity. In model selection, we compared six ML regressors: XGBoost, LightGBM, Random Forest, SVM, KNN, and MLP. Logistic Regression was excluded because it is essentially dedicated to binary classification. The comprehensive performance radar chart (Figure 5c) and residual analysis (Figures 5d and S17) demonstrated that the ensemble tree models (XGBoost, LightGBM, and Random Forest) also outperformed the others in regression, with LightGBM achieving the highest R^2^, lowest variance, and narrowest error range. The R^2^ value of the optimal model (LightGBM) was 0.64, which was primarily limited by the high-dimensional sparse feature space that led to high data sparsity/distance, as well as by the significant heterogeneity and non-standardized nature of nanozyme research, wherein materials with identical compositions exhibited diverse kinetic parameters under varying testing conditions. Figure 5e presented the scatter plots of predicted versus true values of the optimal model, both training (blue) and test (pink) data were closely distributed around the y = x reference line, demonstrating that the model did not suffer from overfitting and possessed robust generalization ability.

SHAP analysis was also performed to further interpret the black-box regression model and identify the key features contributing strongly to prediction of hydrolase-like activity. As shown in Figure 5f, external conditions, including concentrations of substrate and material, followed by substrate, temperature, and pH, were the most dominant features. Notably, intrinsic material properties, including metal count and valence, as well as functional group also played an important role, consistent with the classification research. These results indicated that the model has successfully captured the synergistic influence of external conditions and intrinsic material properties on hydrolase-like activity, aligning with the physicochemical principles of enzymatic reaction kinetics, as *K*_m_ is intrinsically defined by the substrate concentration at half-maximal velocity, and composition and metal valence dictate the binding affinity of active sites.

### Global Screening of the Nanozyme Database

The optimized classification and regression models were applied for global prediction and screening of the full nanozyme database, aiming to identify potential false-negative materials (*i.e.*, materials not annotated with hydrolase-like activity in original publications) and uncover novel high-performance candidates. In the workflow, the classifier predicted whether a material had hydrolase-like activity, and the regressor estimated its corresponding activity level.

Figure 5g presented the highly skewed distribution of predicted hydrolase probabilities for all database samples, consistent with the limited representation of hydrolase-like activity in the original data. The red dotted line (0.35) represented the optimal classification threshold determined by maximizing F1 score for the hydrolase label on the test set. Nanozymes with probabilities exceeding this threshold were considered candidate hydrolase mimics. Figure 5h displayed the predicted lg*K*_m_ distribution of the candidate hydrolase mimics, which was primarily concentrated between -1 and 0.5, corresponding to *K*_m_ values ranging from approximately 0.1 to 3.2 mM. Figure 5i further presented a scatter plot of predicted hydrolase probabilities versus predicted *K*_m_. The candidate hydrolase mimics were classified as labeled (blue) and novel (red). Labeled samples represented materials already known to possess hydrolase-like activity in the database. Novel candidates were not previously annotated in the database with hydrolase-like activity (false negatives in the original data) but represented potential highly active candidates discovered by classification and regression models with both high hydrolase probabilities and low *K*_m_ (high substrate affinity, filtering by predicted *K*_m_ ≤ the 25th percentile (Q25) threshold). Figures S18 and S19 presented that novel samples had a significantly lower predicted hydrolase probability than labeled samples but a similar level of predicted *K*_m_.

After screening and deduplication based on (Ref, MID), we obtained a shortlist of 503 hydrolase-like nanozyme candidates with high affinity, of which 290 were novel predictions not previously annotated in the database. Recognizing the equal importance of both hydrolase probability and activity, we performed a combined ranking strategy based on normalization to the best-observed values, prioritizing the top ten novel candidates (Table S3). Supporting evidence for these candidates was found in literature outside the database, validating the reliability. The models successfully identified the hydrolase-like potential of CeO_2_-containing composites, which arises from the synergy between surface Lewis acidic Ce sites that polarize substrates and oxygen vacancies that facilitate nucleophilic attack by water molecules.^41–43^ The integration of other hydrolase-mimetic components (such as Pt, Au, and C-dots) synergistically promoted surface hydroxylation and subsequent nucleophilic attack.^43–45^ Metal doping optimized the electronic structure and introduced new active sites in CeO_2_, facilitating substrate adsorption and proton binding. Notably, the predicted Zn-CeO_2_ has been experimentally proven to have exceptional hydrolase-like activity, with catalytic efficiency more than 75-fold higher than that of CeO_2_.^46^ The models also accurately captured the hydrolase-like potential of metal-organic framework (MOF) nanozymes (such as UiO-67) upon modification and introduction of Lewis acidic metal ions (such as Cu^2+^ and Zn^2+^).^47–50^ These results demonstrated the reliability of predictions, recovering false negatives and providing a confident shortlist for future targeted application studies. They further confirmed that the models learned the underlying structure-activity relationships rather than merely memorizing the training labels. Although the inherent sensitivity to diverse substrates and heterogeneous assay conditions makes it challenging to determine a universally comparable experimental *K*_m_ value, this data-driven approach and combined prioritization strategy successfully navigated such experimental limitations to identify promising candidates.

## Conclusion

In conclusion, we have successfully developed a multi-turn-LLM-driven framework that combined prompt engineering and self-reflection/correction mechanisms to overcome the bottleneck of heterogeneous data extraction for structured outputs in nanozyme field, and have established a universal large-scale nanozyme database comprising nearly 70000 pieces of data entries from 3939 publications. With sustainable ability, this database will continue to expand and update as time goes by and new literature is published. In particular, our comprehensive database enabled high-performance ML models for both multi-label classification of seven enzyme-like types (AUC of 0.95) and quantitative regression of hydrolase-like activity (R^2^ of 0.64). SHAP analysis provided feature-level insight into the classification and regression ML models, revealing that although external conditions (such as substrate and radical species) dominated the classification, intrinsic material properties (such as valence and composition) also dictated hydrolase-like performance. Finally, by integrating the two optimized models for global screening, we recovered potential false negatives in the original data and identified novel high-affinity hydrolase-like candidates that were strongly corroborated by literature analysis. Although the inherent heterogeneity of experimental conditions complicates the direct comparison of absolute kinetic parameters, causing the limitation of this work, our study provides a transferable paradigm for transforming vast unstructured publications into actionable scientific knowledge. The further development of this database will also facilitate the standardization of nanozyme measurements for direct activity comparison. Looking forward, the presented AI-driven framework and universal nanozyme database, with continuous updating and expansion, will serve as powerful engines to accelerate the rational design of high-performance nanozymes.

## Acknowledgments

With the assistance of DeepSeek and OpenAI, the Python codes were revised and improved, and the writing was polished. We thank Wenyang Bai and Xinchun Yue for their help for initial database website development. We thank Lizeng Gao, Xingfa Gao, Yunqi Li, and their groups for insightful comments. We thank Hui Wei’s group members Farooq Ahmad, Weifan Chen, Xiwen Chen, Chaoqun Cheng, Yuan Cheng, Jizhou Deng, Jiayuan Feng, Xiaoqian Jiang, Sirong Li, Tong Li, Anqi Lin, Quanyi Liu, Shujie Liu, Yufeng Liu, Faheem Muhammad, Shiyu Sheng, Bo Wang, Quan Wang, Xiaoyu Wang, Yuting Wang, Gen Wei, Jiangjiexing Wu, Siyuan Wu, Jiyuan Yu, Yinuo Yuan, Minxuan Zhang, Yihong Zhang, Min Zhou, Yifu Zhou, and Zijun Zhou for data collection and curation during the construction of the initial version of nanozyme database, and thank Jiansen Wang for the deployment and maintenance of corresponding initial version of nanozyme website, as well as thank them all for testing and feedback of this website. Their work offers valuable experience for us to develop the automatic large-scale nanozyme database. We thank Jiang Bing’ group members Mengyuan Cao, Min Cheng, Yixin Ding, Yiming Feng, Shuyang Guan, Jiayi Hou, Mingge Hou, Luping Li, Shiwei Luo, Zhipeng Shen, Ming Tang, Lulu Wang, Shenghui Wang, Wenhui Wang, Yaxuan Wang, Yifan Wang, Yilei Wang, Huidan Wu, Qianqian Wu, Zixin Wu, Xinxin Xu, Fangjie Yang, Dandan Zhu, Yuanyuan Zhu, and Siyu Zou for document localization. This work was supported by the National Natural Science Foundation of China (W2512074, 22374071, and 72074109), the Key Program of Nanozyme Laboratory in Zhongyuan (NLZKP2024NIC06), the State Key Laboratory of Analytical Chemistry for Life Science (5431ZZXM2501), Yachen Foundation of Nanjing University, Nanjing University–Nanjing Drum Tower Hospital Proof-of-Concept Program, the Fundamental Research Funds for the Central Universities (2025300292), the PAPD Program, and the International Expansion and Enhancement Program by Nanjing University International Affairs Office.

