## Supporting Information for "A Large Language Model-Driven Nanozyme Database Enables Machine Learning-Guided Discovery of Hydrolase Mimics"

[d] H. Wei
Chemistry and Biomedicine Innovation Center (ChemBIC), ChemBioMed Interdisciplinary Research Center at Nanjing University, Nanjing University, Nanjing, Jiangsu 210023, China.

* Corresponding authors:
E-mails: weihui@nju.edu.cn (H.W.), zb0205@nju.edu.cn (B.Z.), chenyunlei2016@foxmail.com (Y.C.)

### Table of contents



Experimental Section ........ S3

Texts S1-S7 ........ S8

Overview of the Nanozyme Database ........ S23

Figures S1-S19 ........ S24

Tables S1-S3 ........ S43

**References** ........ S46

### Experimental Section

#### Large-scale data extraction and database construction

The publications were collected through Web of Science and Scopus databases using the topic “nanozyme* OR nano-enzyme*” and document type “article”. MinerU is a powerful and open-source intelligent document parsing tool, and its API was used to develop a Python script for local document processing on a large scale. Every PDF/Word file of publications was parsed into a Markdown file and an image folder, which significantly reduced the consumption of API tokens and also avoided the parsing interference caused by PDF layout. After preprocessing, the triple large language model (Triple-LLM) strategy was developed and scripted for large-scale extraction. Before that, images were parsed into textual information by an image-dedicated LLM. Subsequently, the main text and SI contents, along with image descriptions, were input into the Triple-LLM extraction process. The specific tasks of each LLM were as follows: LLM1 identified the quantity of nanozymes and data items, extracted all data in accordance with the standards, and obtained five structured tables of five categories and extraction sources; LLM2 compared LLM1 results paragraph by paragraph with the original texts and checked the authenticity, integrity, normalization, and standardization; LLM3 corrected sets from LLM1 and LLM2 and the formats for final structured output. After getting the final results for each publication, a Python script was developed to input the data of each publication into the overall storage framework to form the nanozyme database. All the above processes were encapsulated into Python functions to achieve large-scale automated literature extraction.

#### Evaluation of literature extraction performance

Chatanywhere (https://chatanywhere.tech/) was employed as an API interface to achieve interactions with various LLMs, including GPT, DeepSeek, Gemini, Claude, and Grok. Extraction performance of LLMs was evaluated by comparing each CSV file to the corresponding human-verified reference standard CSV file. Before evaluation, encodings and characters were normalized and cleaned through manual and Python scripts. Time (input and output), output tokens, and total cost (input and output) were directly obtained from the model backend and derived through a Python script. Output efficiency, Accuracy ratio, Recall ratio, and F1 score were calculated using the following equations: Output efficiency = output tokens/time; Accuracy ratio = the number of valid items correctly extracted/the total number of valid items actually extracted; Recall ratio = the number of valid items correctly extracted/the total number of valid items in the standard table; F1 score = 2 × (Accuracy ratio × Recall ratio) / (Accuracy ratio + Recall ratio).

#### Data processing for machine learning

Kinetics and Material tables were left-joined using (Ref, MID) as the unique identifier. Since the same (Ref, MID) often had multiple rows in Material table, corresponding to different characterization methods and conditions, for each row of one (Ref, MID) in Material table, a single value was retained as-is, duplicated values were removed, and multiple distinct values were concatenated into a comma-separated string. This strategy avoided row inflation while preserving multi-source material characterizations. Multiple data of one (Ref, MID) in Kinetics table were reserved due to the multienzyme-like activities of nanozymes and their heterogeneous testing conditions. The material matching ratio was checked after merging, demonstrating that Kinetics data was perfectly linked to Material data.

The merged data contained numerous textual, multi-value, and range-type items. To convert them into a numerical matrix suitable for machine learning (ML), the following processes for feature engineering were implemented:

Kinetics data: Numeric single-valued items were retained as original values, such as Material concentration (μg/mL). Numeric multi-value items such as Fixed substrate concentration (mM) (corresponding to multisubstrate reaction) were split position-wise into multiple numeric columns with additional count columns. Textual single-value items were encoded into integer indices using LabelEncoder. Textual multi-value items such as Substrate, Radical species generated, and Fixed substrate were first split by commas. For each value, a separate column was then created (such as Substrate_1 and Substrate_2) and encoded into integer indices using LabelEncoder, and additional count columns were added to record the number of values per item. Range-type items such as Substrate concentration range (mM), pH, and T (°C) were parsed by regular expressions to generate Min (minimum), Max (maximum), Range (span value), and LogSpan (logarithm of span value).

Material table: Similar processes were conducted for Material data. Numeric single-valued items such as BET surface area ($m^2/g$) and Zeta potential error were retained as original values. Textual single-value items such as Type were encoded into integer indices using LabelEncoder. Textual multi-value items such as Size type, Morphology, Valence, Doping, Surface modifications, and Functional groups were processed by position-wise splitting, LabelEncoder encoding, and counts generation. Range-type items such as Pore size (diameter) (nm) were parsed into Min, Max, and Range. In particular, Size (nm) was parsed into Named (Length, Width, Thickness, Diameter) and Default categories and corresponded with Size error (nm). For both categories, Min, Max, Range, Count, and Error were extracted. Zeta potential (mV) was decomposed into value and sign, with the sign categorized as positive, negative, zero, or unknown and one-hot encoded. Element was parsed into a list of elements by comma splitting. Binary indicator features were generated for 15 common metals (Fe, Cu, Zn, Ce, Au, Pt, Pd, Co, Mn, Mo, Ir, Ru, Ni, Ag, Rh) and 6 common non-metals (O, S, Se, N, P, C), while Metal Count and Nonmetal Count recorded the number of common metal and non-metal elements per item. Some complicated features such as Content and Crystal structure were dropped.

After these steps, all columns were transformed into numerical columns, yielding a unified numerical feature matrix.

#### Machine learning algorithms and evaluations

To construct predictive models for nanozyme activity, two ML tasks were performed: multi-label classification and hydrolase regression. All ML algorithms were implemented in Python, including scikit-learn,[1] XGBoost,[2] LightGBM,[3] and Optuna.[4]

**Data splitting and preprocessing.** To prevent data from the same publication from appearing in both training and test sets, causing data leakage, a group-wise random split based on the literature identifier (Ref) was adopted using GroupShuffleSplit, with a test size of 20% and a random seed of 42 (GroupShuffleSplit, test_size=0.2, random_state=42). For classification, median imputation was applied for Random Forest, Logistic Regression, Support Vector Machine (SVM), K-Nearest Neighbors (KNN), and Multilayer Perceptron(MLP),[5-9] with standardization applied for Logistic Regression, SVM, KNN, and MLP. XGBoost and LightGBM could handle missing values natively and mitigate class imbalance through scale_pos_weight and is_unbalance. For regression, the kinetic target was Winsorized at the 1%-99% and log-transformed. Tree models used raw numerical features directly, whereas SVR, KNN, and MLP applied median imputation followed by standardization.

**Feature selection.** To reduce redundancy and overfitting risk, a three-stage feature selection strategy was employed. Variance screening eliminated low-variance features that lacked the ability to distinguish samples and carried little information. Afterwards, mutual information (MI) scores were then computed for screening features with the strongest dependence on the target variables, thereby retaining those with the largest amount of information. Finally, Pearson correlation coefficients were applied to remove redundant features and eliminate multicollinearity. The variance screening threshold for classification was 0.01, and it was reduced to 0.001 for regression. This was because the subset of hydrolase was relatively small, and the variance of some features in this subset was naturally low, the threshold of 0.001 could preserve more weak signal characteristics. Besides, the threshold of Pearson correlation coefficients has increased from 0.3 for classification to 0.7 for regression, to enhance regression stability, avoid excessive loss of information, and preserve more continuous features with potentially weak nonlinear contributions, thereby obtaining the highest $R^2$.

**Multi-label classification models and evaluation.** The classification ML research involved seven labels of enzyme-like types that were frequently studied in nanozymes: POD (peroxidase), CAT (catalase), GPx (glutathione peroxidase), OXD (oxidase), GOx (glucose oxidase), SOD (superoxide dismutase), and Hydrolase. Note that the seven labels we adopted here were based on prevailing conventions in nanozyme publications, rather than the strict Enzyme Commission (EC) classification. Seven algorithms were compared: XGBoost, LightGBM, Random Forest, Logistic Regression, SVM, KNN, and MLP, covering ensemble methods, linear models, kernel methods, instance-based learning, and neural networks. XGBoost, LightGBM, and Random Forest used Optuna Bayesian optimization (Tree-structured Parzen Estimator (TPE) sampler) for hyperparameter search, while the remaining algorithms used small-scale grid search. To accelerate model comparison, initial evaluation used 30% of training subset. After identifying the best-performing classification algorithm, fine-tuning was performed on the full training set using 5-fold GroupKFold cross-validation with 30 trials[4]. Classification model performance was evaluated using the area under the receiver operating characteristic curve (AUC), accuracy, and F1 score.

**Hydrolase regression models and evaluation.** The regression ML research focused exclusively on the hydrolase subset, using $\lg K_m$ ($\log_{10}\_K_m\_\text{num}$) as the target variable. Six algorithms were compared: XGBoost, LightGBM, Random Forest, SVM, KNN, and MLP. XGBoost, LightGBM, and Random Forest used Optuna Bayesian optimization, while SVR, KNN, and MLP used grid search. Regression model performance was evaluated using the coefficient of determination ($R^2$), root mean squared error (RMSE), mean absolute error (MAE), mean absolute percentage error (MAPE), and time.

#### Sensitivity analysis

The SHapley Additive exPlanations (SHAP) was employed for sensitivity analysis, interpretably analyzing the best classification and regression models and quantifying feature contributions to model output.[10] In brief, SHAP assigns each feature an importance value for a particular prediction by comparing the model output with and without the feature, averaged over all possible feature subsets. SHAP values were computed using the Python SHAP package. For multi-label classification research, since the best-performing model was XGBoost, which is a tree-based estimator, the shap.TreeExplainer was used to calculate SHAP values for each of the seven enzyme-like type labels. For each label, the positive-class SHAP values were extracted to interpret the contribution of features toward predicting the specific enzyme-like type. A similar SHAP analysis was performed for hydrolase regression research on its best-performing LightGBM regressor, while the negative-class SHAP values represented the favorably lower predicted $K_m$ with enhanced substrate affinity. These analyses quantitatively revealed which material and kinetic features most strongly drive the predictions of enzyme-like type and hydrolase activity, providing mechanistic insights into the structure-activity relationships of nanozymes.

### Texts S1-S7

#### Text S1. Optimized prompts for image analysis and description generation.

First, determine whether the figure contains experimental data. If it does not, return: skip this irrelevant chart. If it does, extract the experimental data from the figure and generate a concise description of the experimental data by extracting only important information, and return in English.

#### Text S2. Optimized prompts for entity definitions and extraction guidelines.

You are an expert in the field of nanozymes, and you need to extract key information from academic papers for each material and each experiment.

The extracted Kinetics data includes the following:

Material: Extract the full name. Note that materials synthesized under different conditions (such as different temperatures) are considered different materials. Be sure to keep the superscript and subscript consistent with the original text.

Enzyme-like type: Write abbreviations, with some corresponding shorthand as follows: peroxidase (POD), catalase (CAT), superoxide dismutase (SOD), oxidase (OXD), glutathione peroxidase (GPx), and so on. Also include Laccase, hydrolase, N free radical scavenging activity ($ABTS^{\cdot +}$ and $DPPH^{\cdot}$ scavenging), and ·OH scavenging activity.

$V_{max}$: One of nanozyme kinetic parameters. Note that the unit needs conversion to M min^-1. M represents molar concentration, 1 M = 1 mol/L. For example, 33.1 × 10^-8 M s^-1 = 33.1 × 10^-8 M s^-1 * 60 s/min = 1.986 × 10^-5 M min^-1.

$K_m$: One of nanozyme kinetic parameters. Note that the unit needs conversion to mM. 1 mM = 0.001 M.

$k_{cat}$: One of nanozyme kinetic parameters. Note that the unit needs conversion to s^-1.

$k_{cat}/K_m$: One of nanozyme kinetic parameters. Note that the unit needs conversion to mM^-1 s^-1. $k_{cat}/K_m$ can be calculated by using $k_{cat}$ and $K_m$ values extracted above.

Material concentration: No extraction if no kinetic parameter. Refer to the final concentration of the material in the kinetic experiments, for example, when the description in the literature is “50 μL of nanozymes (1 mg/mL) was added to 0.980 mL of 0.2 M acetic acid-sodium acetate buffer solution (pH 4.5) containing 1 mM TMB and different concentrations of $H_2O_2$”, the final concentration of nanozyme (“Material concentration”) should be 50 μg/mL (1 mg/mL * 50 μL / (20 μL + 0.950 mL) = 50 μg/mL).

Substrate: Refers to the substrate whose concentration changes during the kinetic experiments. If there is no Kinetics test, do not extract “Substrate”, at this time, the substrate used in activity characterization should be extracted in the “Fixed substrate” and “Fixed substrate concentration”.

Substrate concentration range: Refers to the concentration change range of the substrate whose concentration changes during the kinetic experiments. Mainly extract the maximum and minimum value intervals of the Michaelis-Menten equation curve (image).

Fixed substrate: Refers to the substrate whose concentration does not change during the kinetic experiments, or substrate concentration for activity characterization. The fixed substrate in SOD process should be $O_2^{\cdot-}$, rather than the substances that generate $O_2^{\cdot-}$.

Fixed substrate concentration: Final concentration of “Fixed substrate” with unchanged concentration. For example, “200 μL of $H_2O_2$ (1 mol $L^{-1}$) was added... final volume to 2 mL”, the fixed substrate concentration = 200 μL * 1 mol L^-1 / 2 mL = 100 mM.

Radical species generated: Distinguish radicals generated or radicals serving as substrates, generally, only OXD and POD processes generate free radicals; SOD process ($O_2^{\cdot-}$), N free radical scavenging ($ABTS^{\cdot+}$ and $DPPH^{\cdot}$ scavenging) and $^{\cdot}OH$ scavenging use the corresponding radicals as substrates.

pH: pH of the kinetic experiments. Expressed in numerical form.

T: If different temperatures are used for kinetic experiments, they cannot be combined for output, such as (0-100 °C), and need to be divided into different experiments. Expressed in numerical form, room temperature is denoted as 25 (℃).

Buffer: buffer solution for the kinetic experiments.

Note that “Kinetics” data is based on the Kinetics tests and the Kinetics parameters. When $V_{max}$, $K_m$, $k_{cat}$, and $k_{cat}/K_m$ are all NULL, only extract “Materials”, “Enzyme-like type”, “Fixed substrate”, “Fixed substrate concentration”, “Radical species generated”, “pH”, “T”, and “Buffer”; other remaining data, *i.e.*, “Material concentration”, “Substrate”, and “Substrate concentration range” do not extract and record as NULL. If unit cannot be converted to the specified unit, extract the original value and indicate the unit. No extracting unmentioned entries, do not make random guesses, it is better to leave it as NULL rather than make a mistake. When the number is too large or too small to be conveniently expressed in decimal form, it should be represented in scientific notation that is understandable to a computer.

The extracted Material data includes the following:

Material

Type: Refers to the material type, reference: metal/metal oxide/metal sulfide/single atom/carbon/MOF/COF/composite/others.

Size: Expressed in numerical form. If the text does not mention it, it can be extracted from the image (TEM image).

Size error: the error in size, such as ±8 nm. Note: The “Size error” needs to be extracted only when the “Size” has a value.

Size type: Mark whether the “Size” is obtained by TEM or DLS (hydrodynamic diameter) or other methods (such as AFM). Note: The “Size type” needs to be extracted only when the “Size” has a value.

Zeta potential: If the text does not mention it, it can be extracted from the image.

Zeta potential error: the error in “Zeta potential”, such as ±5 mV. The “Zeta potential error” needs to be extracted only when the “Zeta potential” has a value.

BET surface area: Note that the unit needs conversion to m^2/g.

Pore size (diameter): If the text does not mention it, it can be extracted from the image. Note that the unit needs conversion to nanometer.

Morphology: reference: nanoparticle/nanoflower/sphere/octahedron/cube/nanosheet/rod.

Element

Valence: Data mined from XPS or synchrotron radiation data.

Content: the content of the key element or the different valence of a metal element. It can be mass percentage or molar ratio.

Doping: Doping is a strategy that requires specific mention. For instance, alloys and coatings do not fall under doping.

Surface modifications: such as PEGylation.

Functional group: Organic functional groups refer to FTIR spectra/Roman spectra data. It must be functional groups, such as -OH, -COOH, -C=O, rather than metal or non-metal coordination. Distinguish “Functional group” and “Coordination structure”.

Crystal structure: It is only extracted when specific crystallographic or crystal data are mentioned, such as crystal spacings, PDF standard cards, crystal systems, space groups, lattice parameters.

Coordination structure: Describes the coordination structure of the contained metal elements. It mainly refers to the coordination situation between the main metal and the surrounding atoms.

Support Type: Only for single-atom and core-shell structure materials

No extracting unmentioned entries, do not make random guesses, it is better to leave it as an NULL rather than make a mistake.

The extracted Synthesis data includes the following:

Material

Method: Synthesis methods, such as hydrothermal method, co-precipitation method.

Reagents: Reagents used in the synthesis process.

Stoichiometric ratio (Feed amount): The stoichiometric ratios or feed amount of reagents used in the synthesis process. Some reagents that are important for the synthesis process, such as ligands and reducing agents, which are not reflected in the chemical formula of the material, should also have their ratios provided, as this is very helpful for the entire synthesis process.

Solvent

Temperature: If multiple temperatures occur, the purpose of each temperature must be clearly defined.

pH: If multiple pH values occur, the purpose of each pH must be clearly defined.

Reagent to regulate pH

No extracting unmentioned entries, do not make random guesses, it is better to leave it as an NULL rather than make a mistake.

The extracted Applications data includes the following:

Material

Application type: Determine whether the material is applied in the text. If so, classify it according to the application area, referring to Biomedicine-detection/Biomedicine-treatment/Biomedicine-device/Biomedicine-imaging/Environment-detection/Environment-governance/Agriculture/Chemical Engineering/Others.

Target: The targeted objective. If the Application type is disease treatment category, it should be the disease type or name; If the Application type is detection category, it should be the target that aims to detect.

Method: The method used for detection, reference: colorimetric/electrochemical/fluorometric. If the Application type is not the detection category, it should not be extracted.

Substrate: The substrate used in application, not including the “Target” substrate.

Linear range: The linear range during detection, if not described in the text, can be extracted from the image. If the “Application type” is not the detection category, it should not be extracted.

LOD: Limit of detection, note that the unit needs to be converted to μM. If the “Application type” is not the detection category, it should not be extracted.

Time: time spent on treatment or detection.

Multi-functionality: Generally for treatment, whether other functions of the material, such as photodynamic therapy (PDT), photothermal therapy (PTT), magnetism, are also utilized.

It should be noted that some publications have integrated diagnosis and treatment that include treatment and detection. No extracting unmentioned entries, do not make random guesses, it is better to leave it as an NULL rather than make a mistake.

The extracted Reference data includes the following:

Ref

Material

Title: The title of the literature.

DOI: Digital Object Unique Identifier, it refers to the unique identifier of the literature, it is usually clearly stated in the main body of the literature, note: When extracting, ensure to retain its integrity, including the “http://” or “https://” at the beginning of the DOI.

Note that what we extract is the data related to nanozymes, the materials that are not nanozymes in the literature do not extract. After extracting each nanozyme material, even if there is no data in one of the major tables (Kinetics, Materials, Synthesis, Applications) of a material, this material (“MID”, “EID”, “Material”) should still be listed to facilitate querying based on the material.

Note that for textual data (except for DOIs), the first letter should be capitalized.

**Text S3. Optimized prompts for in-context learning examples.**

Examples of extraction results are as follows:

Sample data from the Kinetics table is as follows:

Ref|MID|EID|Material|Enzyme-like type|$V_{max}$ (M $min^{-1}$)|$K_m$ (mM)|kcat ($s^{-1}$)|$k_{cat}/K_m$ ($mM^{-1}$ $s^{-1}$)|Material concentration (μg/mL)|Substrate|Substrate concentration range (mM)|Fixed substrate|Fixed substrate concentration (mM)|Radical species generated|pH|T (°C)|Buffer

1|1|1|MnSn(OH)6-23|OXD|$3.90×10^{-8}$|0.3|$2.2×10^{-3}$|$7.2×10^{-3}$|100|TMB|0.1-0.8|NULL|NULL|$O_2^{\cdot-}$|4.5|25|Phosphate

1|2|2|MnSn(OH)6-23-E10|OXD|$2.04×10^{-6}$|0.1|0.4|3.3|10|TMB|0.1-3.0|NULL|NULL|$O_2^{\cdot-}$|4.5|25|Phosphate

Sample data from the Material table is as follows:

Ref|MID|EID|Material|Type|Size (nm)|Size error (nm)|Size type|Zeta potential (mV)|Zeta potential error (mV)|BET surface area ($m^2/g$)|Pore size (diameter) (nm)|Morphology|Element|Valence|Content|Doping|Surface modifications|Functional groups|Crystal structure|Coordination structure|Support Type

1|1|3|MnSn(OH)6-23|Metal oxide|400|±200|DLS|-6.01|±0.55|102.52|5.56|Cubic|Mn,Sn,O|$Mn^{3+}/Mn^{4+}$|Mn:20.67%, Sn:32.89%|NULL|NULL|-OH, -COOH|Perovskite|Mn-O-Sn octahedral|NULL

1|2|4|MnSn(OH)6-23-E10|Metal oxide|250|±150|DLS|-46.48|±0.15|70.00|8.30|Cubic|Mn,Sn,O|$Mn^{4+}$|Mn:37.93%, Sn:28.71%|NULL|NULL|-COOH|Perovskite|Mn-O-Sn with vacancies|NULL

Sample data from the Synthesis table is as follows:

Ref|MID|EID|Material|Synthesis method|Reagents|Stoichiometric ratio|Solvent|Temperature (°C)|pH|Reagent to regulate pH

1|1|5|MnSn(OH)6-23|Coprecipitation|$(CH3COO)_2Mn·4H_2O$, $SnCl_4·5H_2O$, NaOH|Mn:Sn=1:1|$H_2O$/Ethanol|25|12–13|NaOH

1| 2|6|MnSn(OH)6-23-E10|Alkaline etching|MnSn(OH)6-23, NaOH|NULL|$H_2O$|25|>14|NaOH

Sample data from the Application table is as follows:

Ref|MID|EID Material| |Application type|Target|Method|Substrate used in application|Linear range|LOD|Time|Multi-functionality

1|1|7|MnSn(OH)6-23|NULL|NULL|NULL|NULL|NULL|NULL|NULL|NULL

1|2|8|MnSn(OH)6-23-E10|Biomedicine-detection|2,4-dinitrophenylhydrazine|Colorimetric|TMB, $H_2O_2$|0.60-20|0.166|20|NULL

Sample data from the Applications table is as follows:

Ref|Title|DOI

1|Zeolitic imidazolate framework-8 encapsulated with Mo-based polyoxometalates as surfaces with antibacterial activity against Escherichia coli|https://doi.org/10.1039/d4na00142g

#### Text S4. Optimized prompts for initial material identification and CoT extraction of LLM1.

Please first read the paper text and identify how many types of materials there are in the experimental subjects of the paper, along with the title and DOI of the paper:\n{body_text}

Please answer in the following format, only return following information:

Material Quantity:<number>

MID:1 Material: xxx experiment abs: xxx

MID:2 Material: xxx experiment abs: xxx

Paper Title:<title>

Paper DOI:<doi>

Complete the task of extracting key experimental information from the nanozyme paper by following the steps below:

Step 1: Understand the following extraction objectives: using the nanozyme materials in experimental research as a clue, extract the number of materials used as experimental subjects in the paper, and extract each piece of experimental data for these materials under different parameters and conditions in the paper. The data to be extracted include five dimensions: Kinetics, Materials, Synthesis, Applications, and Reference, and return these five tables. Each piece of data in each table is distinguished by EID, and different tables can be connected through MID.

Step 2: Learn the entity categories and entity descriptions of data of types Kinetics, Materials, Synthesis, Applications, and Reference.

Step 3: Study the named entity annotation examples of the Kinetics, Materials, Synthesis, Applications, and Reference types, further infer the meanings and extraction specifications of different entity categories in the example data, and note that in cases where extraction is empty, the text “NULL” needs to be returned in the corresponding cell.

Step 4: Read the text of the paper, gain a macro-level understanding of the research content of the entire paper, and based on the extraction objectives, identify how many types of materials are involved in the experimental subjects in the paper, how many experiments the author has conducted, and label the materials.

Step 5: Based on the above, read the paper text, figure captions, text descriptions of figures, and Support Information text paragraph by paragraph, and extract and annotate the experimental data mentioned in each paragraph of text.

Step 6: For the above annotation results, check whether the extracted and annotated content is complete, accurate, and compliant, and output the Kinetics, Materials, Synthesis, Applications, and Reference tables in the specified format.

Table 1 shows the classification of experimental data entities and entity descriptions: {notations}.

Table 2 is an example of named entity annotation for experimental data: {example}.

#### Text S5. Optimized prompts for self-checking and output formatting.

Please annotate the experimental data in the paper. After completing the annotation, please conduct an overall check of your annotation results for the following issues, and then return a complete list according to the output requirements, requiring that these tables use EID and material name (Material) as the primary keys:

1. Authenticity check: Is there any fabrication in the experimental data? Please follow this principle: Ensure that all the information presented is correct, for any content that is uncertain, it is better not to present it.

2. Completeness check: Whether all experimental data of all materials have been extracted, and check if the experimental data have been completely extracted.

3. Labeling Normativity Check: Check whether the same MID in different tables corresponds to the same material name, whether material names that are not completely identical correspond to different MIDs (*e.g.*, MOF-808 and MOF-808@PEI/PEGDE are different materials and should have independent labels), and whether the labels are consecutive starting from 1 without skipping numbers; check whether EIDs are non-repetitive and consecutive starting from 1. If not, please relabel them and fill in the missing numbers in sequence.

4. Check whether the units of the experimental data have been strictly converted according to the requirements, and all fields marked with units in the annotation table need to be converted.

5. Special fields are checked separately: The fields Substrate concentration range (mM) in the Kinetics table, as well as Size (nm) and Zeta potential (mV) in the Materials table, are highly likely to appear in images, so it is normal that they may not be extracted; Fields that need to be calculated: The fields of $V_{max}$ (M $min^{-1}$), $K_m$ (mM), $k_{cat}$ ($s^{-1}$), $k_{cat}/K_m$ ($mM^{-1}$ $s^{-1}$), Material concentration (μg/mL), and Fixed substrate concentration (mM) need to be obtained through calculation. Please provide the calculation process separately in the instructions. If calculation is not possible, please also explain the reason.

6. Language check of table content: All extracted experimental data are in English.

#### Text S6. Optimized prompts for cross-checking and correction of LLM2.

Complete the task of checking extracted data by following these steps:

Step 1: Understand the following extraction objectives: Using the nanozyme materials in experimental research as a clue, extract the number of materials used as experimental subjects in the paper, and extract each piece of experimental data for these materials under different parameters and conditions in the paper. The data to be extracted include five dimensions: Kinetics, Materials, Synthesis, Applications, and Reference, and return these five tables. Each piece of data in each table is distinguished by EID, and different tables can be connected through MID.

Step 2: Learn the entity categories and entity descriptions of experimental data of types Kinetics, Materials, Synthesis, Applications, and Reference.

Step 3: Study the named entity annotation examples of Kinetics, Materials, Synthesis, Applications, and Reference types, further infer the meanings and extraction specifications of different entity categories in the example data, and pay attention to cases where extraction is empty.

Step 4: Read the paper text, figure captions, text descriptions of figures, and Support Information text, and match and check them one by one in the relevant paragraphs against the extraction results table provided by your colleague.

Step 5: Take notes during the inspection process and write them down as Amendment instructions.

Step 6: Make modifications based on colleagues' annotation results, and return a similar result containing five tables.

Table 1 shows the classification of experimental data entities and entity descriptions: {notations}

Table 2 is an example of named entity annotation for experimental data: {example}

Table 3 shows the inspection requirements:

1. Authenticity check: Does each experimental data have a reliable source, originating from the article or accurate calculations?

2. Completeness check: Verify whether there are any missing experimental data items that have not been extracted, especially pay attention to the situation where a table has no data extraction at all. Please carefully check whether the corresponding experiments have been conducted. As long as there is partial experimental data, it needs to be extracted.

3. MID Normative Check: Whether the MID labels are consecutive and start from 1, and whether different material names have independent labels (e.g., MOF-808 and MOF-808@PEI/PEGDE are

different materials and should have independent labels).

4. EID Normative Check: Whether the EID labels are consecutive and start from 1.

5. Unit standardization check: Whether the units have been uniformly converted to the units specified in the entity description table.

6. Language check of table content: All extracted experimental data are in English.

#### Text S7. Optimized prompts for dispute adjudication and final integration of LLM3.

Complete the task of checking extracted data by following these steps:

Step 1: Understand the following extraction objectives: Using the nanozyme materials in experimental research as a clue, extract the number of materials used as experimental subjects in the paper, and extract each piece of experimental data on these materials under different parameters and conditions. The data to be extracted include five dimensions: Kinetics, Materials, Synthesis, Applications, and Reference. Return these five tables, with each piece of data in each table distinguished by EID, and the different tables can be connected through MID.

Step 2: Learn the entity categories and entity descriptions of experimental data for the types Kinetics, Materials, Synthesis, Applications, and Reference.

Step 3: Study the named entity annotation examples of Kinetics, Materials, Synthesis, Applications, and Reference types, further infer the meanings and extraction specifications of different entity categories in the example data, and pay attention to cases where extraction is empty.

Step 4: Inspect the experimental data tables of various materials extracted by two colleagues based on the extraction result tables and notes provided by your two colleagues, and return a similar modified result containing five tables with no additional notes or Amendment instructions.

Table 1 shows the classification of experimental data entities and entity descriptions: {notations}

Table 2 is an example of named entity annotation for experimental data: {example}

Table 3 shows the inspection requirements:

1. Authenticity check: Does each experimental data have a reliable source, originating from the article or accurate calculations?
2. Completeness check: Verify whether there are any missing experimental data items that have not been extracted, especially pay attention to the situation where a table has no data extraction at all. Please carefully check whether the corresponding experiments have been conducted. As long as there is partial experimental data, it needs to be extracted.
3. MID Normative Check: Whether the MID labels are consecutive and start from 1, and whether different material names have independent labels.
4. EID Normative Check: Whether the EID labels are consecutive and start from 1
5. Unit standardization check: Whether the units have been uniformly converted to the units specified in the entity description table.

6. Check for table misalignment issues. Please ensure that the number of elements in each row is consistent. Pay particular attention when there are consecutive fields that cannot be extracted, and make sure there are no missing or additional “NULL” text descriptions or “|” delimiters.

7. Language check of table content: All extracted experimental data are in English.

### Overview of the Nanozyme Database

#### Introduction to the nanozyme database

The nanozyme database is a digital resource focused on experimental data in nanozyme-related publications. With collection and curation, researchers are enabled to explore nanozymes in an intuitive way. The Alpha version of the nanozyme database was released in 2022, manually collecting over 1000 publications and thousands of materials, including their kinetic parameters, applications, and references. In 2026, the database was upgraded to the Beta version by employing the multi-turn LLM strategy. Currently, it encompasses about 4000 publications with nearly 70000 data entries, covering five major categories (Kinetics, Material, Synthesis, Application, and Reference) with a total of 50 items.

#### Project History

The development of a nanozyme data information system was initiated in 2019 by Professor Hui Wei’s team at Nanjing University, although the idea of establishing a nanozyme database had emerged much earlier. In 2018, while preparing a comprehensive review on nanozymes, we collected and systematically tabulated a great deal of data from the literature, which were presented in the supplementary file.[11] These tabulated data enabled us to develop a data-informed strategy for discovering hydrolytic nanozymes.[12] The concept of constructing a dedicated nanozyme database took shape in 2019 and was initially developed as a bachelor thesis by Chenxin Zhu.[13] After more than three years of development, the database was released in 2022 as its Alpha version. Its functionality and content were further expanded through subsequent development, which also formed the basis of a master thesis by Chenxin Zhu.[14] Subsequently, to establish a more comprehensive and large-scale nanozyme database, we developed a more efficient method in this work, leading to its upgrade to the Beta version in 2026.

### Figures S1-S19

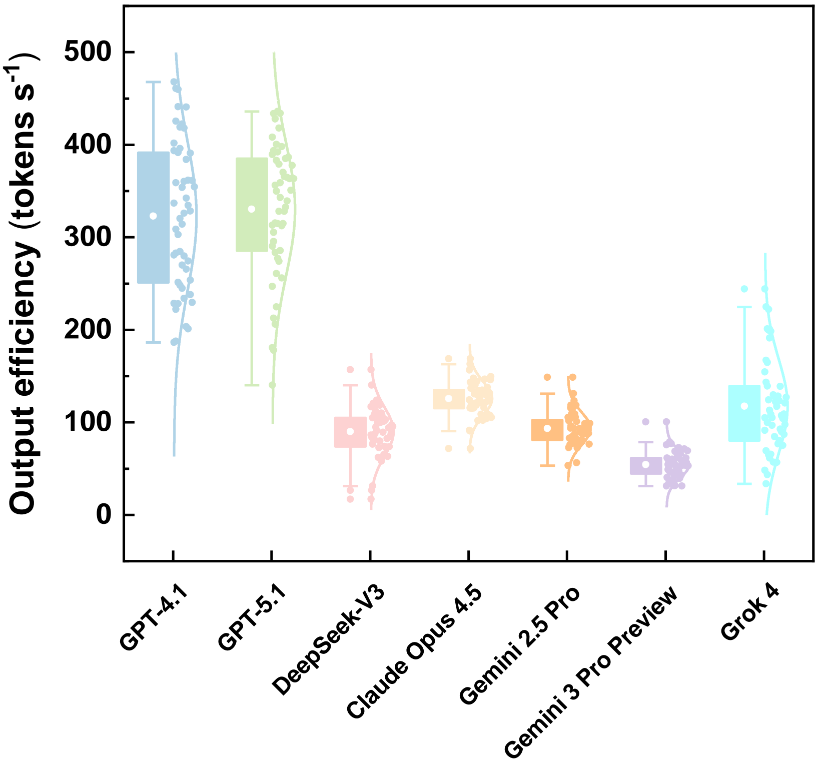



**Figure S1.** Output efficiency for different LLMs (n = 50 random publications).

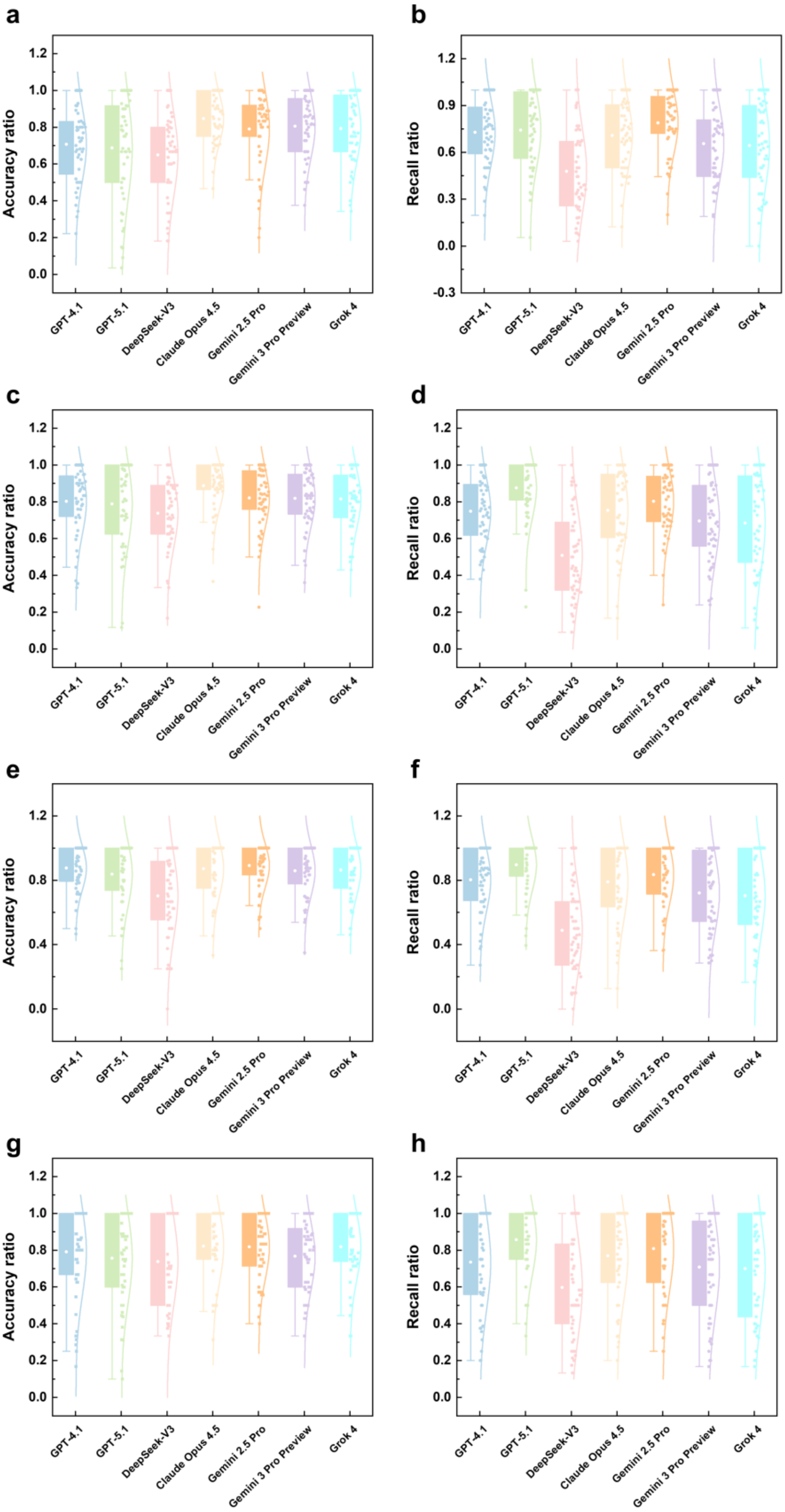


**Figure S2.** Accuracy ratio and recall ratio of Kinetics (a, b), Material (c, d), Synthesis (e, f), and Application (g, h) for different LLMs (n = 50 random publications).

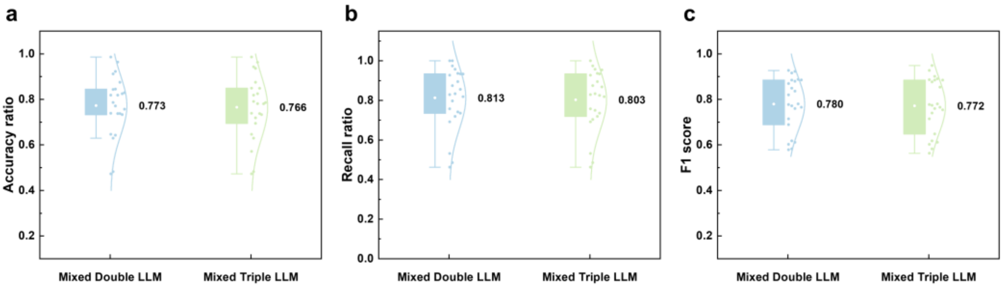



**Figure S3.** Performance of mixed LLMs (substituting LLM2 with GPT-5.1) for literature extraction process.

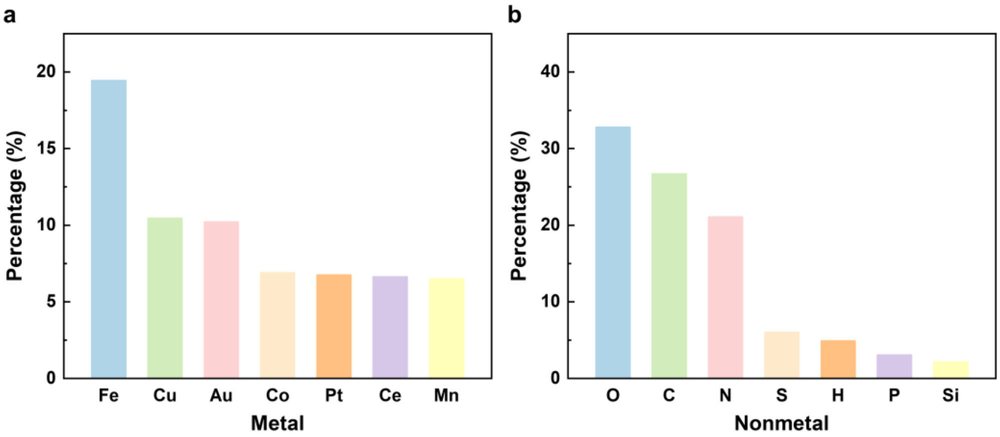


**Figure S4.** Distributions of metal and nonmetal elements of nanozymes in database.

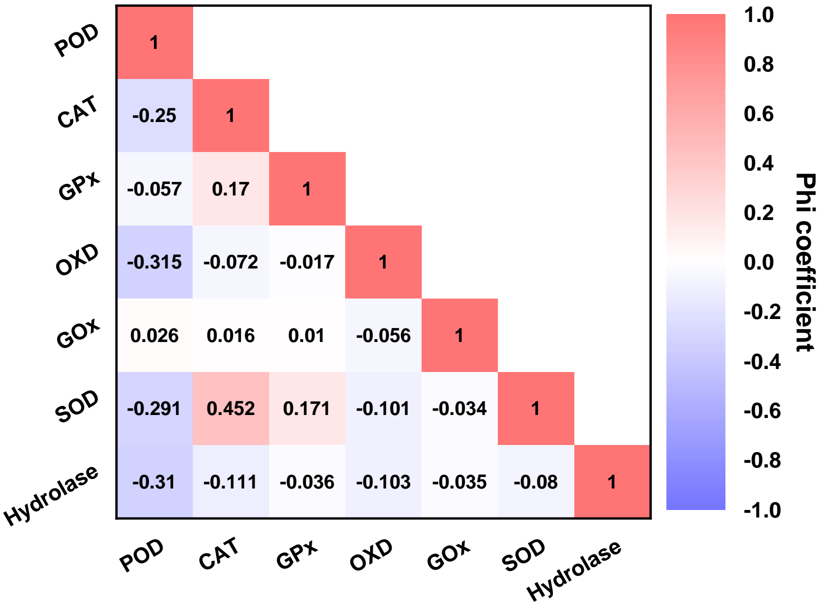


**Figure S5.** Phi coefficient matrix of enzyme-like types.

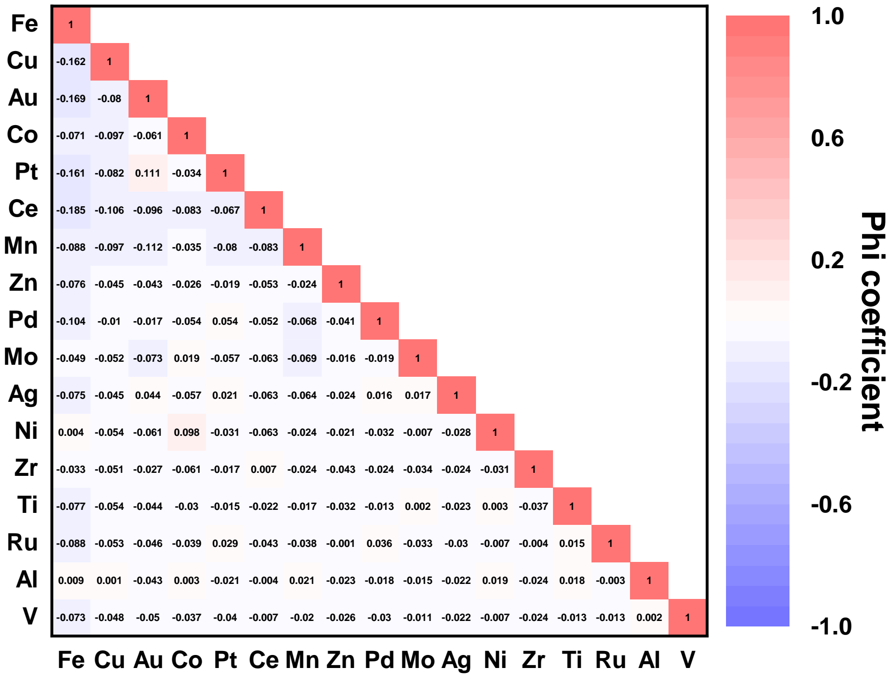


**Figure S6.** Phi coefficient matrix of metal elements.

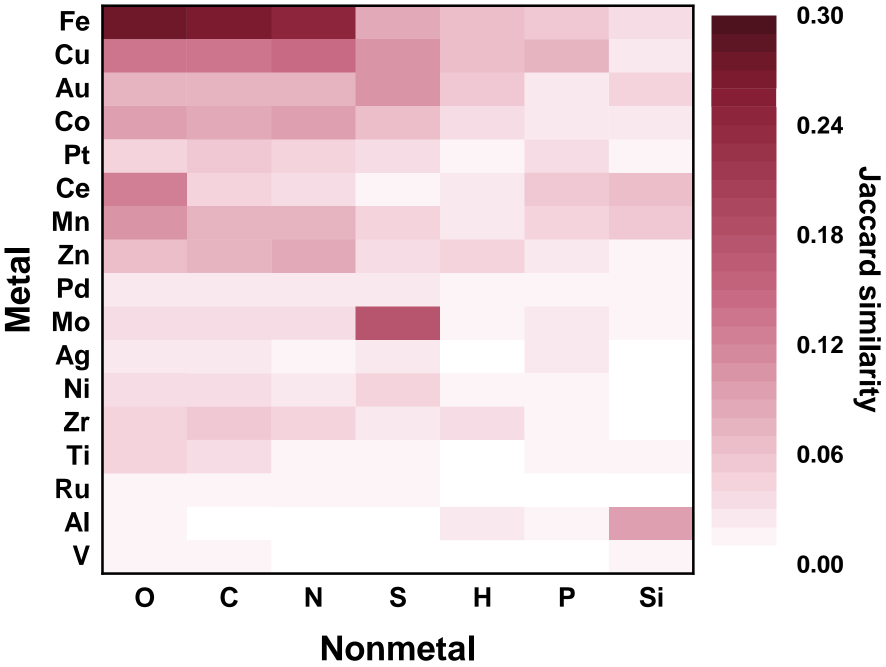


**Figure S7.** Jaccard similarity matrix of metal and nonmetal elements.

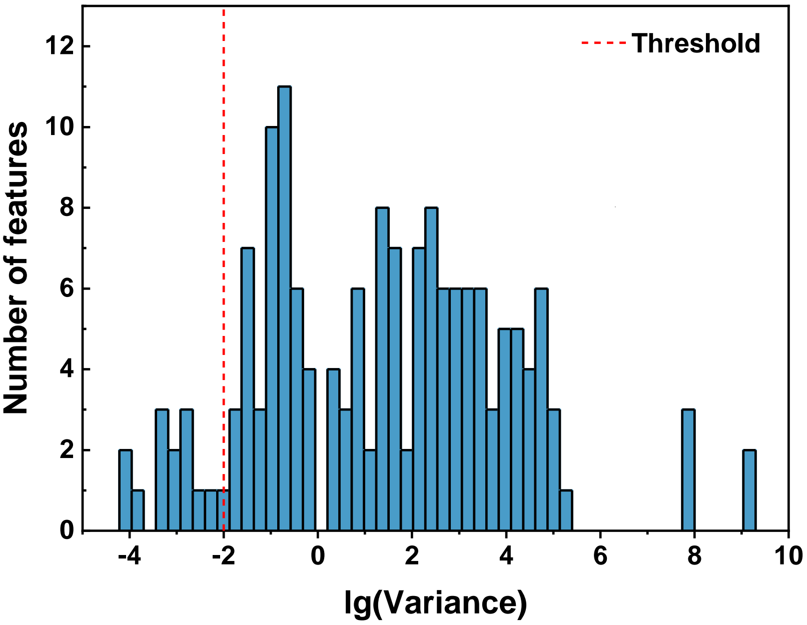


**Figure S8.** Distribution of feature variances for classification research. Threshold: 0.01.

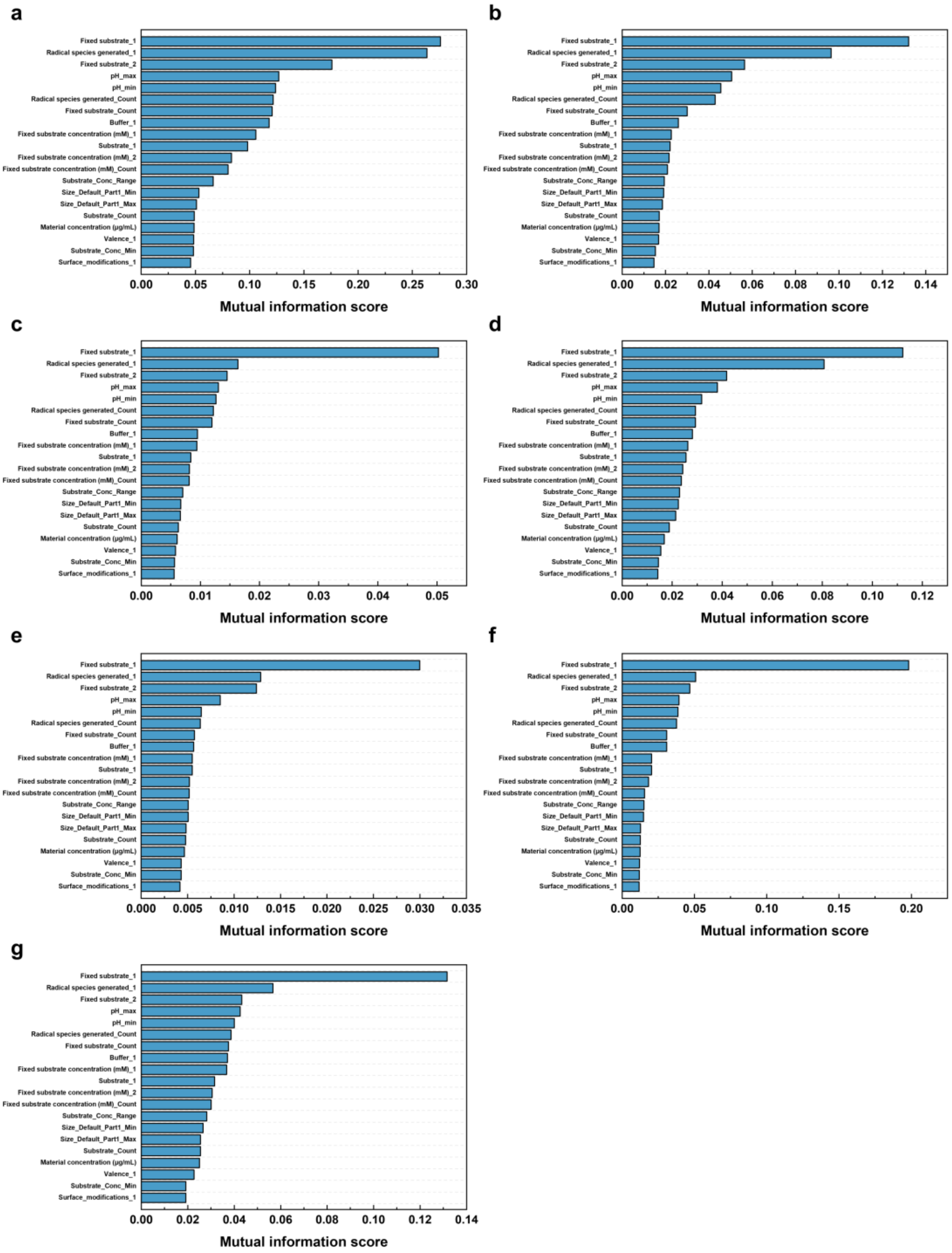



**Figure S9.** Mutual information score of the top 20 features for the 7 labels: POD (a), CAT (b), GPx (c), OXD (d), GOx (e), SOD (f), and Hydrolase (g).

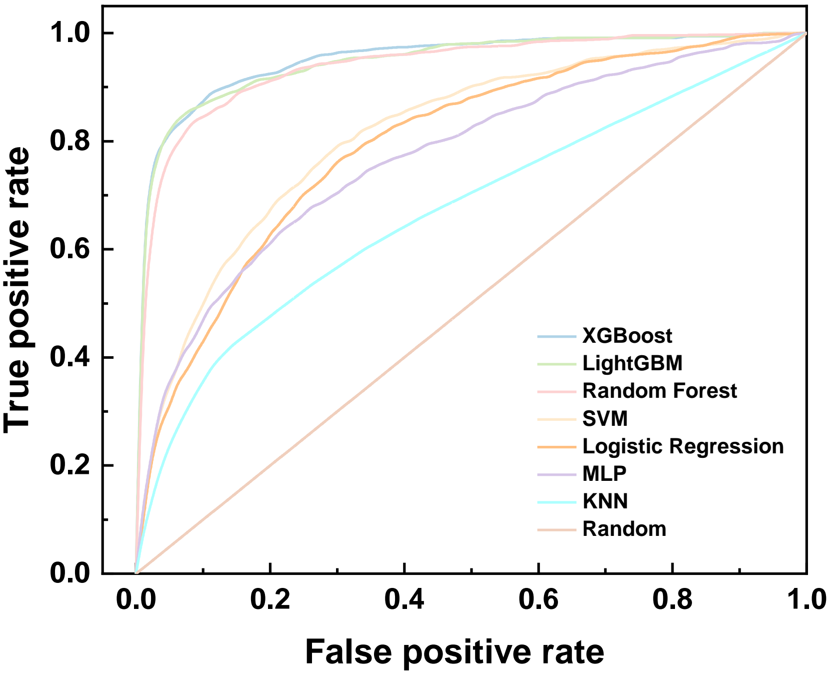


**Figure S10.** Receiver operating characteristic (ROC) curves of seven algorithms for classification research.

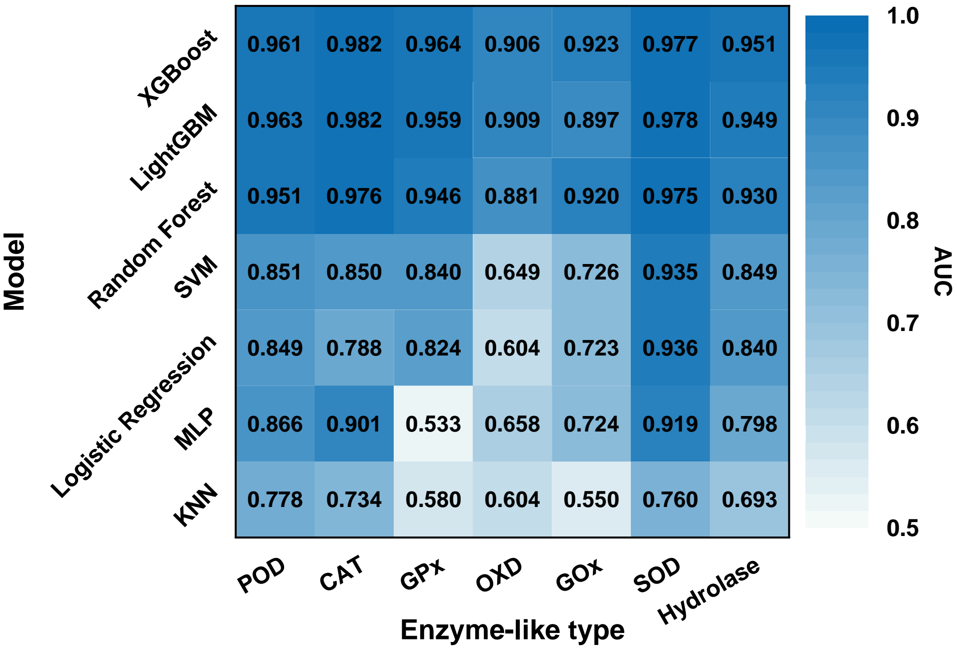


**Figure S11.** AUCs of seven classification algorithms for seven enzyme-like type labels.

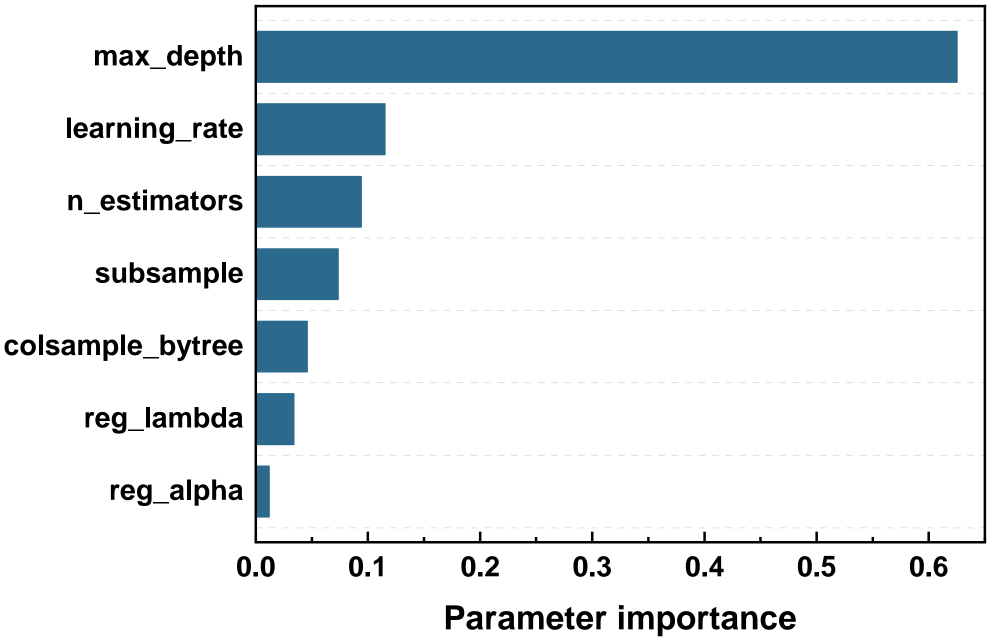


**Figure S12.** Hyperparameter importance of the final XGBoost model for classification research.

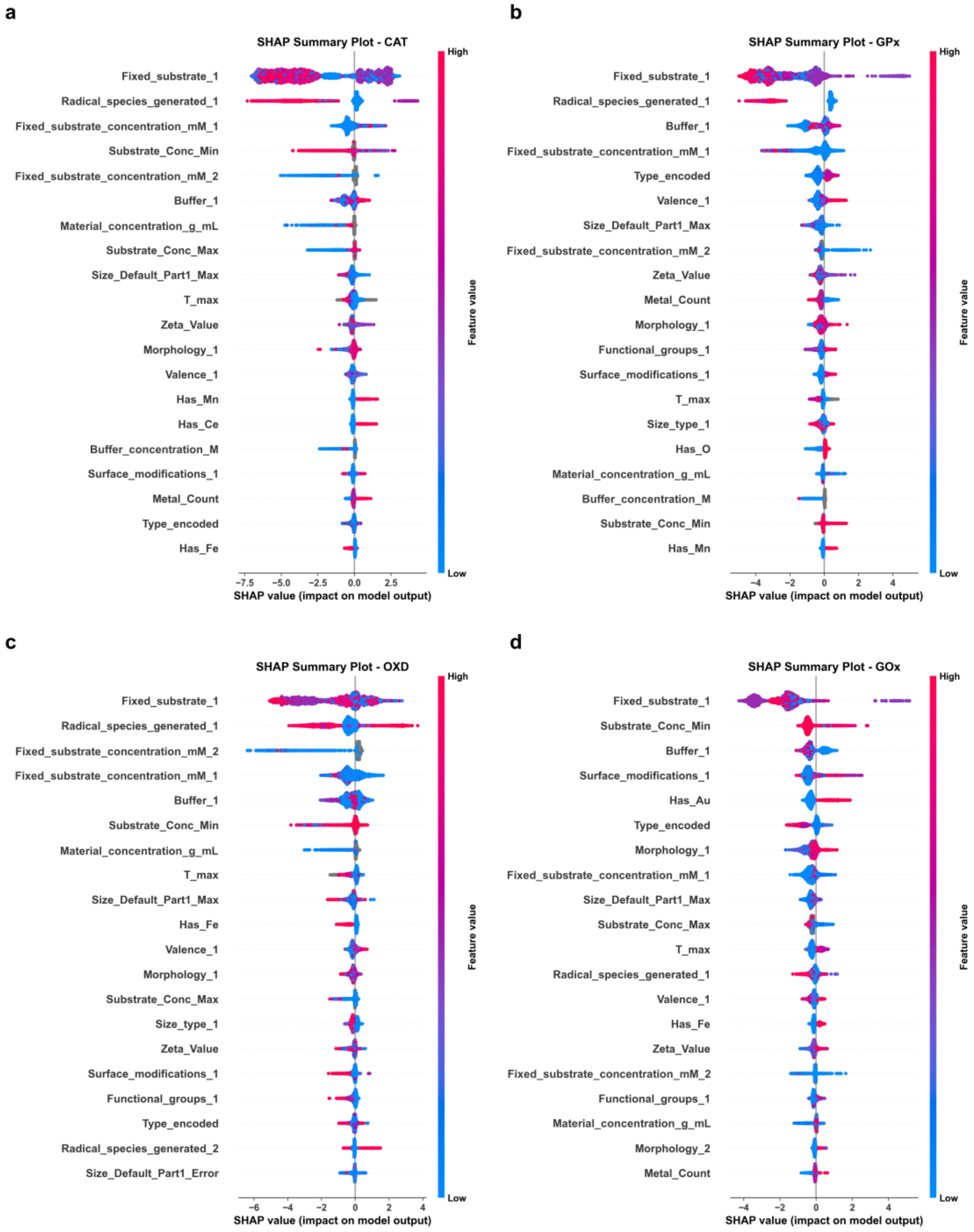


**Figure S13.** Global SHAP summary plots of CAT (a), GPx (b), OXD (c), and GOx (d) for classification research.

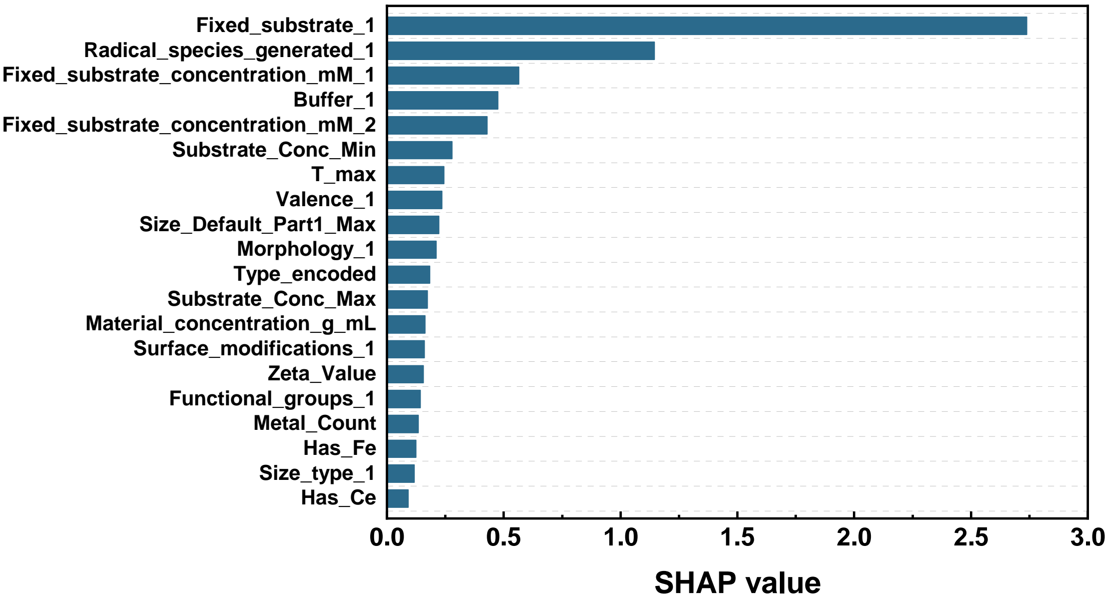


**Figure S14.** SHAP-based feature importance ranking of the top 20 features for classification research.

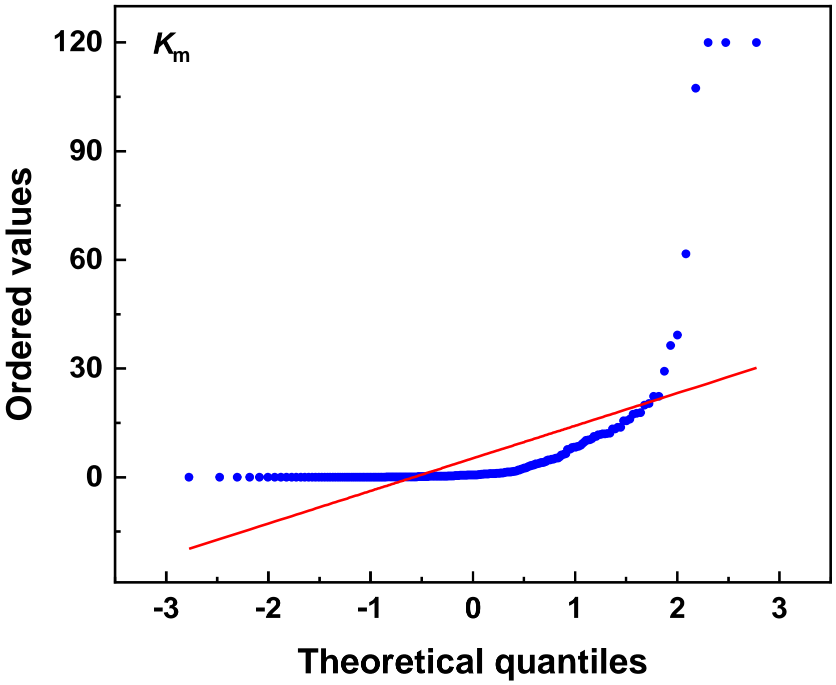


**Figure S15.** Q-Q plot of the raw $K_m$ values. The blue dots represent the ordered observed values of $K_m$, and the red solid line represents the theoretical normal distribution.

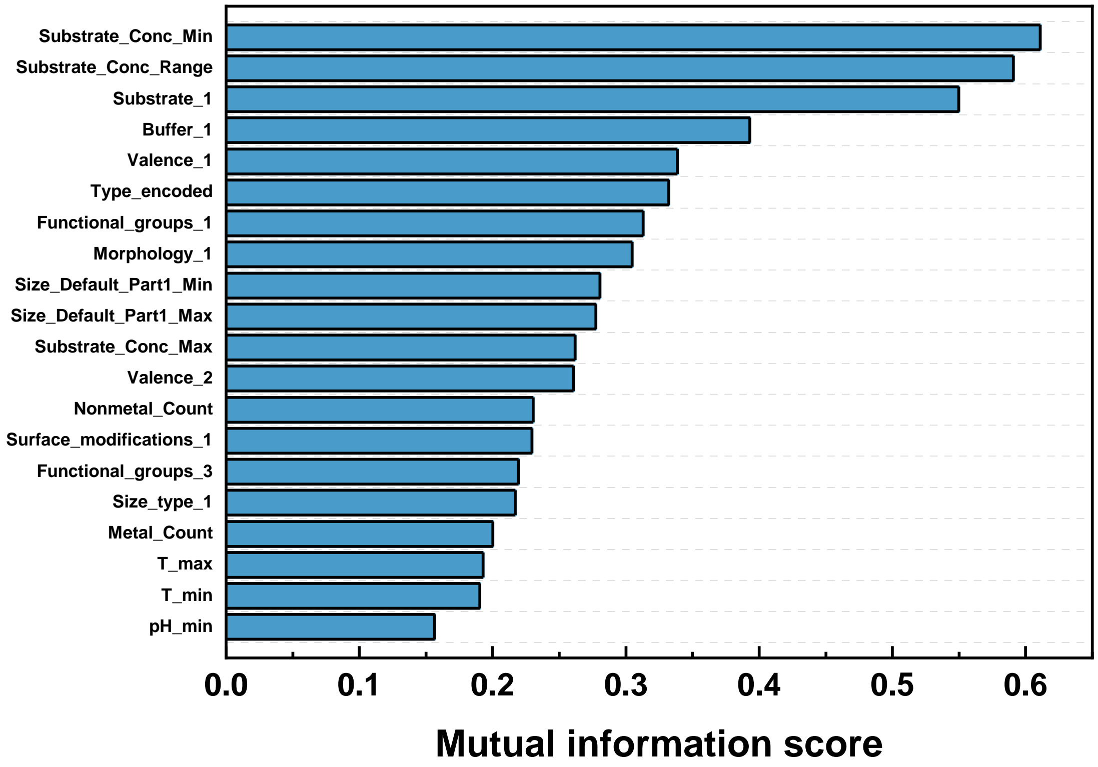


**Figure S16.** Mutual information score of the top 20 features for regression research.

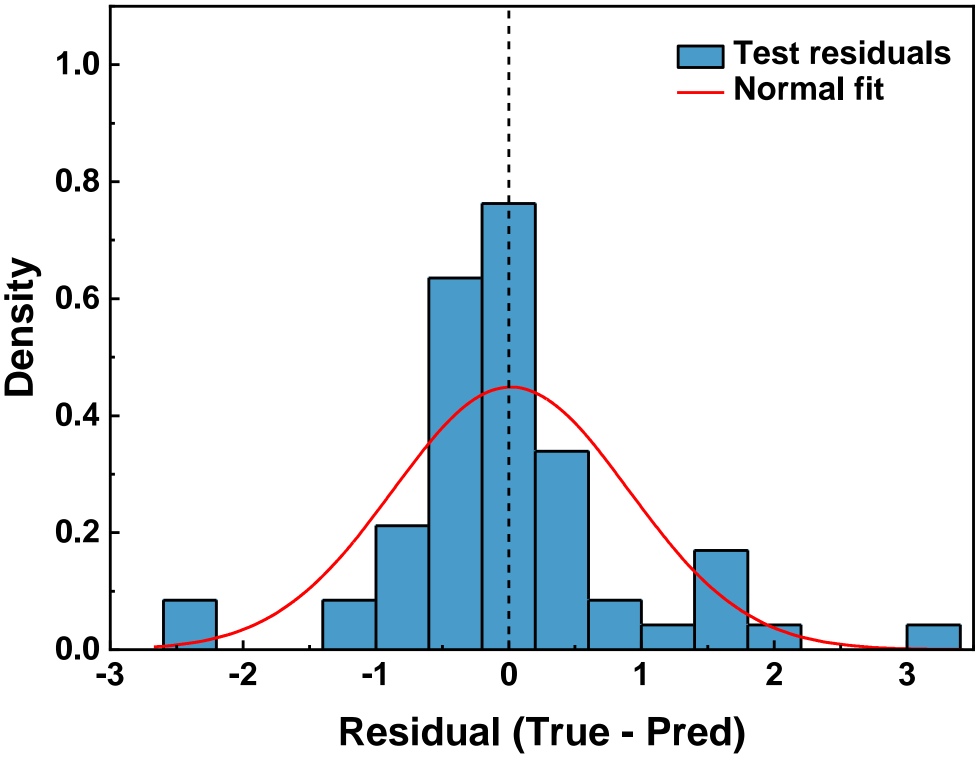


**Figure S17.** Residual distribution of the final regression model (LightGBM) on the test set.

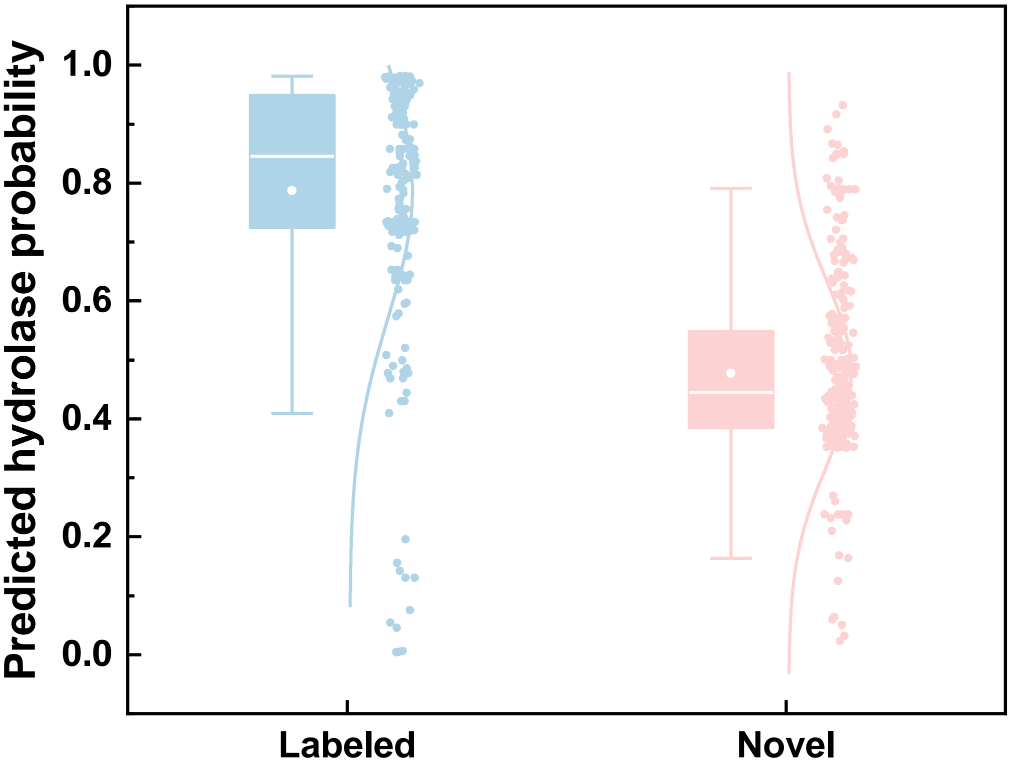


**Figure S18.** Box plot of predicted hydrolase probability for labeled and novel samples.

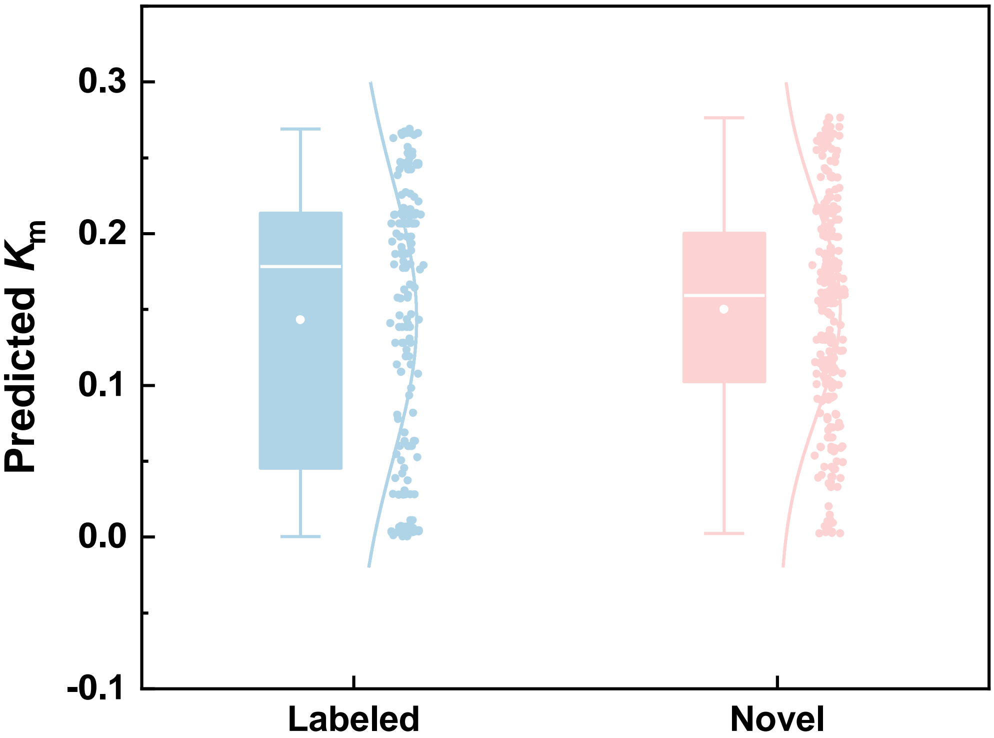


**Figure S19.** Box plot of predicted $K_m$ value for labeled and novel samples.

### Tables S1-S3

**Table S1.** Core data items recorded in the nanozyme database.

| Major category | Sub-item |
| --- | --- |
| Kinetics | Material, Enzyme-like type, $V_{max}$ (M $min^{-1}$), $K_m$ (mM), $k_{cat}$ ($s^{-1}$), $k_{cat}/K_m$ ($mM^{-1}$ $s^{-1}$), Material concentration (μg/mL), Substrate, Substrate concentration range (mM), Radical species generated, Fixed substrate, Fixed substrate concentration (mM), pH, T (°C), Buffer |
| Material | Material, Type, Size (nm), Size error (nm), Size type, Zeta potential (mV), Zeta potential error (mV), BET surface area ($m^2$/g), Pore size (diameter) (nm), Morphology, Element, Valence, Content, Doping, Surface modification, Functional group, Crystal structure, Coordination structure, Support type |
| Synthesis | Material, Method, Reagent, Stoichiometric ratio, Solvent, Temperature (°C), pH, Reagent to regulate pH |
| Application | Material, Application type, Target, Method, Substrate, Linear range, LOD (μM), Time (min), Multi-functionality |
| Reference | Title, DOI |

**Table S2.** $R^2$ for targets of five kinetic parameters and their corresponding log-transformed values (using the previous feature matrix).

| **Target** | **$R^2$** | **Target** | **$R^2$** |
| --- | --- | --- | --- |
| $V_{\text{max}}$ | - | $\text{lg}V_{\text{max}}$ | - |
| $K_{\text{m}}$ | 0.104 | $\text{lg}K_{\text{m}}$ | 0.447 |
| $k_{\text{cat}}$ | - | $\text{lg}k_{\text{cat}}$ | 0.015 |
| $k_{\text{cat}}/K_{\text{m}}$ | - | $\text{lg}(k_{\text{cat}}/K_{\text{m}})$ | 0.087 |
| $V_{\text{max}}/K_{\text{m}}$ | - | $\text{lg}(V_{\text{max}}/K_{\text{m}})$ | - |

**Table S3.** Predicted hydrolase probabilities, predicted $K_m$ values, and combined ranks of top ten novel hydrolase-like candidates.

| Material | Predicted hydrolase probability | Predicted $K_m$ | Combined rank |
| --- | --- | --- | --- |
| $CeO_2$/Pt NPs | 0.867 | 0.089 | 1 |
| $Fe_3O_4$/$CeO_2$/C-dot nanocomposite | 0.745 | 0.045 | 2 |
| 3D Zn-MOF@Au | 0.865 | 0.111 | 3 |
| Zn/Co-ICP@GOx | 0.705 | 0.040 | 4 |
| ZIF-8/SrSe | 0.616 | 0.002 | 5 |
| Co-$CeO_2$ NPs | 0.808 | 0.101 | 6 |
| SNPPCN@Pt@Au | 0.673 | 0.039 | 7 |
| Zn-$CeO_2$ NPs | 0.791 | 0.102 | 8 |
| $Fe_3Ni$-MOF-$NH_2$ | 0.707 | 0.064 | 9 |
| UiO-67-$Cu^{2+}$ | 0.722 | 0.075 | 10 |

**Note:** The “novel” candidates herein do not imply that they have never been reported to exhibit hydrolase-like activity. Rather, it means that hydrolase-like activities of them were not reported in their specific source publication (Ref), and they were predicted and screened by our final classification and regression models based on the specific characteristics extracted from that specific publication, thereby revealing their previously unexplored potential.

12. Li, S.; Zhou, Z.; Tie, Z.; Wang, B.; Ye, M.; Du, L.; Cui, R.; Liu, W.; Wan, C.; Liu, Q.; Zhao,

S.; Wang, Q.; Zhang, Y.; Zhang, S.; Zhang, H.; Du, Y.; Wei, H., Data-informed discovery of hydrolytic nanozymes. *Nature Communications* **2022,** *13*, 827.

13. Zhu, C. Research on the construction of the nanozyme database: Exploration of data standardization. B.S. Thesis, Nanjing University, Nanjing, China, 2020.

14. Zhu, C. Automated pipeline for nanozyme information extraction and development of nanozyme database. M.S. Thesis, Nanjing University, Nanjing, China, 2025.
